# MED24, a subunit of the mediator complex, exerts proapoptotic, proinflammatory, and insulin-secretory functional effects in human and rodent beta-cell models

**DOI:** 10.64898/2026.12.15.774130

**Authors:** Anne Bak Jørgensen, Marietta Kokla, Cecilie Amalie Brøgger Svane, Jesper Johannesen, Simranjeet Kaur, Michala Cecilie Burstein Prause, Joachim Størling

## Abstract

**Background:** Inflammation- and immune-mediated beta-cell death is the underlying cause of type 1 diabetes (T1D). The multi-subunit mediator complex (MED) plays a key role in gene transcription by physically bridging enhancer-bound transcription factors and the general transcription machinery at gene promotor regions. One of the MED subunits, *MED24*, lies within a T1D-associated locus and is expressed in human beta cells, making it a possible causative candidate gene. We therefore hypothesized that MED24 plays a role in the regulation of beta-cell function and/or inflammation-induced beta-cell apoptosis.

**Methods:** *MED24* expression was evaluated in both primary human and mouse beta cells and pancreatic islets using available datasets. siRNA-mediated gene knockdown in the beta-cell models rat INS-1E and human EndoC-βH5 cells was used to assess the functional role of MED24. Apoptosis was evaluated by caspase 3/7 activation and levels of cytoplasmic nucleosomes. Cytotoxicity was measured by extracellular cytoplasmic protease activity. Beta-cell function was examined by insulin secretion assay and cytokine secretion by immune-based multiplex assays. The impact of MED24 on the transcriptome was evaluated by RNA sequencing.

**Results:** Increased *MED24* expression was observed in beta cells from T1D donors and non-obese diabetic mice. siRNA-mediated knockdown of MED24 suppressed cytokine-induced apoptosis of INS-1E cells, but not EndoC-βH5 cells. In INS-1E cells, MED24 knockdown correlated with reduced levels of key stress markers including inducible nitric oxide synthase (iNOS) and C/EBP homologous protein (CHOP). Knockdown of MED24 decreased glucose- and forskolin-stimulated insulin secretion in EndoC-βH5 and INS-1E cells, respectively. RNA sequencing of EndoC-βH5 cells revealed discrete transcriptional effects of MED24. Finally, MED24 knockdown reduced cytokine-induced interleukin (IL)-8 and eotaxin secretion from EndoC-βH5 cells.

**Conclusions:** MED24 exerts important functional effects in beta cells that could be relevant in the context of islet inflammation and T1D development.

## Introduction

Type 1 diabetes (T1D) is a chronic metabolic disease caused by inflammation and autoimmune destruction of the insulin-producing pancreatic beta cells leading to insulin deficiency and a collapse of blood glucose regulation. Beta-cell destruction in T1D involves complex innate and adaptive immune mechanisms including pro-inflammatory cytokines that exert direct toxic effects on the beta cells and prime the beta cells for CD8^+^ T-cell-mediated killing via upregulation of MHC class I. Interleukin (IL)-1β and interferon (IFN)-γ are two important cytokines that contribute to beta-cell demise in T1D (1,2). Upon receptor binding, these cytokines trigger signaling cascades that converge at the level of transcription factors leading to profound transcriptional changes. The transcriptional effects include both activation and repression of gene expression resulting in modulation of gene networks that culminate in cellular stress and activation of cell death pathways including executioner caspases 3 and 7 leading to apoptosis (3–7). Intriguingly, cytokines also increase the expression and secretion of multiple cytokines and chemokines, thereby fueling a proinflammatory islet environment with aggravated immune cell infiltration and beta-cell destruction (3,4,8).

The two master transcription factors activated by IL-1β and IFNγ are nuclear factor kappa-light-chain-enhancer of activated B cells (NFκB) and signal transducer and activator of transcription 1 (STAT1), respectively. Genetic ablation or pharmacological inhibition of NFκB or STAT1 reduce cytokine-induced beta-cell apoptosis and cytokine and chemokine production underlining the important role of these transcription factors and transcriptional changes in deleterious cytokine biology (9,10).

The multi-subunit mediator complex (MED) is a large, conserved regulator of gene transcription in all eukaryotes (11,12). MED is composed of subunits 1 to 31 divided into four modules: head, middle, tail, and the transiently associated kinase module (13,14). MED regulates gene transcription by forming a functional bridge between transcription factors bound at enhancer regions and the general transcription machinery at promotor regions (13). The MED complex plays an important role in regulation of transcription initiation, elongation, pausing, and termination (15). The head and middle of the MED complex attract and facilitate assembly of the general transcription machinery, including the preinitiation complex, general transcription factors, and RNA polymerase II (16), whereas the tail module selectively binds gene-specific transcription factors (14,17). The transiently associated kinase module regulates transcription through phosphorylation of transcription factors and RNA polymerase II (18,19).

Multiple MED subunits show tissue- or cell-type-specific expression and function thereby enabling specific and tightly controlled regulation of gene expression important for cellular functions including growth, differentiation, metabolism, and programmed cell death (17,20–25). Not surprisingly, genetic variation or aberrant expression of individual MED subunits have been linked to a number of human pathologies including several cancer types (26), liver fibrosis (27), fatty liver (28) and Maturity-onset diabetes of the young 1 (MODY1) (29).

Despite the essential role of the MED complex, in both basal and regulated gene expression, little is known about its role in the regulation of beta-cell gene transcription. A recent study demonstrated reduced levels of subunit MED15 in isolated pancreatic islets from patients with type 2 diabetes and linked MED15 to maturation of both human and mouse beta cells (30,31). Additionally, subunit MED25 was shown to interact with the transcription factor hepatocyte nuclear factor 4α (HNF4α) responsible for the dominant inherited diabetes form MODY1, and MED25 played an important role in early development and beta-cell function (29). Apart from these studies, the roles and functions of individual MED subunits in beta cells remain unknown.

Interestingly, the gene encoding the tail module of the MED complex, MED24 lies within a T1D-associated locus on chromosome 17q21 (32) and is expressed in human beta cells, suggesting it as a putative functional T1D candidate gene. Given that MED24 in other cells has been reported involved in embryogenesis (20,25), programmed cell death (22), and growth of cancer cells (33–35), we sought to investigate the function of MED24 in beta cells focusing on its possible role in cytokine-induced cell death and insulin secretory impairment using rodent and human cell models. Our results suggest that MED24 has critical functional effects in beta cells that might be relevant in the context of understanding T1D pathogenesis.

## Materials and methods

### In vitro cell culture of beta-cell models

Rat INS-1E cells (36) were cultured in RPMI 1640 medium containing 10% FBS, 100U/ml penicillin, 100µg/ml streptomycin and 50µM beta-mercaptoethanol. All experiments were performed at ∼80% confluency.

EndoC-βH5 cells (Human Cell Design), a non-proliferative human beta-cell line, were seeded directly after thawing in plates coated with beta-coat and cultured in ULTI-beta1 medium according to manufacturer’s recommendations (37).

Isolated primary human islets (Prodo Laboratories) were cultured in F10-Nut medium containing 10% FBS, 100U/ml penicillin and 100µg/ml streptomycin. For the experiments, the medium was supplemented with 2% human serum and 100U/ml penicillin and 100µg/ml streptomycin.

### Gene-specific MED24 knockdown

Gene-specific knockdown of *MED24* was performed by liposome-based transfection using Lipofectamine RNAiMax (Invitrogen #13778075) in combination with ON-TARGETplus siRNA SMARTpool targeting MED24 (Dharmacon Reagents #L-021247-00 and L-107902-02). ON-TARGETplus Non-targeting Pool siRNA was included as transfection control (Dharmacon Reagents #D-001810-10). siRNA concentrations applied were 15nM in INS-1E cells and 30nM in EndoC-βH5 cells.

### Cytokine stimulation

INS-1E cells were exposed to a combination of 30pg/ml recombinant mouse IL-1β (BD Biosciences #554577) and 1ng/ml recombinant rat IFNγ (R&D Systems #585-IF) for 20 h for all cell death assays, glucose-stimulated insulin secretion (GSIS) and gene expression assays. EndoC-βH5 cells were exposed to 25ng/ml recombinant human (rh) IFNγ (PeproTech #300) for 96 h for all cell death assays and 48 h for GSIS and gene expression assays. Isolated human islets were exposed to a combination of 357pg/ml rh IL-1β (R&D Systems #201-LB) and 25ng/ml rh IFNγ for up to 24 h.

### Assessment of apoptosis and cytotoxicity

Apoptosis levels in INS-1E and EndoC-βH5 cell fractions were determined by Caspase-Glo 3/7 Activity Assay (Promega #8090) according to manufacturer’s protocol.

In addition, apoptosis levels in INS-1E cells were analyzed by Cell Death Detection ELISA plus (Roche #11774425001) according to manufacturer’s protocol.

Levels of cell cytotoxicity in INS-1E and EndoC-βH5 cells were measured through extracellular cytoplasmic protease activity by CytoTox-Glo Cytotoxicity Assay (Promega #G9290) according to the manufacturer’s protocol.

Luminescence or absorbance were quantified for all assays using a Tecan M200 plate reader.

### Glucose-stimulated insulin secretion

The GSIS assay protocol was adapted from previously described protocols in EndoC-βH5 (3) and INS-1E cells (38). For EndoC-βH5, beta-Krebs with 0.1% fatty acid free BSA was used and for INS-1E Krebs Ringer Buffer supplemented with 4 mM NaHCO3, 0.2% fatty acid free Bovine Serum Albumin (BSA) and 1 mM HEPES was used, hereafter both referred to as KRB. EndoC-βH5 and INS-1E cells were washed in KRB followed by a reset in KRB without glucose for 1 h. The cells were then exposed to KRB with low glucose (0 mM or 2 mM, respectively) or high (20 mM) glucose for 40 or 30 minutes, respectively. KRB and cell lysates were collected for measurement of insulin secretion and cellular content by Human insulin ELISA (Mercodia #10-1113-01) and High range rat insulin ELISA (Mercodia #10-1145-01), according to the manufacturer’s protocols.

### Nitric oxide production

Nitric oxide (NO) production in INS-1E cells was determined through quantification of accumulated nitrite in the cell culture medium. The nitrite concentration was quantified as described previously using Griess reagent (39) and detected by absorbance at 540nm using a Tecan M200 Pro multiplate reader.

### Gene expression analysis by real-time quantitative PCR

Total RNA was collected and extracted using the RNeasy Mini Kit (Qiagen #74104) and reverse-transcribed using the iScript cDNA synthesis Kit (Bio-Rad #1708891). Gene expression analysis was performed by real-time polymerase chain reaction (qPCR) using gene-specific TaqMan Gene Expression Assays and TaqMan Fast Advanced Master Mix (Thermo Fisher Scientific #4444557). qPCR was performed with Taqman Gene Expression Assays specific for rat *Med24*, *Atf4*, *Chop*, *Dp5*, *Puma*, *Bcl2,* and *Nos2,* or human *MED24*. All steps were performed according to the manufacturer’s protocol with an input of 10 ng cDNA for the qPCR analysis. Relative gene expression was determined by the 2^-ΔΔCt^ normalized to housekeeping gene *GAPDH* for EndoC-βH5 cells and *Hprt1* for INS-1E cells (40).

### Western blotting

Western blotting was performed as previously described (41). In short, EndoC-βH5 cells, human islets, and INS-1E cells were harvested using Ripa lysis buffer supplemented with 5µM EDTA and 1X Halt protease- and phosphatase inhibitor cocktail (Thermo Scientific # 78440). Lysate concentrations were determined by DC protein Assay (Bio-Rad #5000112) and analyzed by western blotting using antibodies specific to MED24 (Bethyl Laboratories #A301-472A), cleaved caspase 3 (Cell Signaling Technology (CST) #9661), iNOS (BD Transduction Laboratories #610432), BAX (CST #2772), CHOP (Santa Cruz #7351), p-STAT1 (CST #7649), CXCL10 (CST #14969) and GAPDH (Abcam #9482). Protein levels were quantified using the Fiji ImageJ software and normalized to housekeeping protein GAPDH as loading control.

### Cytokine and chemokine secretion

Accumulated secreted inflammatory factors were measured in the culture medium from EndoC-βH5 cells using the V-PLEX Proinflammatory Panel 1 Human Kit (#N05049A) and V-PLEX chemokine panel 1 Human Kit (#K15047D) on a MESO Quickplex SQ 120 instrument (Meso Scale Diagnostics). Sample values below the limit of detection (LOD) were imputed using the LOD/√2 method (42).

### RNA sequencing

Twenty-four libraries across 6 experimental groups (non-transfected, siNEG and siMED24 transfected with or with IFNγ) with 4 samples per group were sequenced. Total RNA was isolated using the RNeasy Mini Kit (Qiagen #74104) and treated with DNase using the DNA-free DNA removal kit (Invitrogen #AM1906). Libraries were prepared using the Illumina Stranded Total RNA prep with Ribo-Zero protocol and sequenced to a minimum depth of 25 million reads per sample.

Sequencing reads were processed using nf-core/rnaseq in Nextflow. Transcript abundance was estimated with Salmon against GRCh38 transcript refence with genomic decoys (43). Transcript-level estimates summarized at the gene level were done using tximport (44).

### RNA sequencing analysis

Differential expression was analyzed in R (version 4.3.2) using DESeq2 (version 1.42.1) (45). Genes were retained if they had counts of at least five in at least two samples within a comparison. The model was *∼pair + cytokine* for IFNγ within each transfection group, and *∼ pair + transfection* for siMED24 versus siNEG within each cytokine condition. In both models, *pair* identifies the matched biological replicates. The pairwise comparisons used 8 samples from 4 matched pairs, and the interaction model used 16 samples from 4 experiments. DESeq2 used a parametric dispersion trend and automatically substituted a local fit where needed. Wald test p-value were adjusted with Benjamini-Hochberg separately for each procedure log -foldchanges were shrunken using apeglm (46). Genes were classified as differentially expressed if the adjusted p-value was <0.05 and the absolute shrunken log -fold change was ≥0.5.

Hallmark gene set enrichment analysis (GSEA) was performed for the three IFNγ versus untreated comparisons using fgsea (version 1.28.0). The Supplementary Methods S1 describe quality control and enrichment analysis in more detail, and also software and package versions are provided.

### Data handling and statistical analysis

Experimental data were analyzed using GraphPad Prism 11 and are presented as individual values with mean ± standard error of the mean (SEM). The effect of cytokine stimulation time was assessed using repeated measures one-way ANOVA with a significance level of 0.05 (p-value ≤ 0.05). Comparisons between two groups used paired or unpaired Student’s T-test, depending on the experimental design. Statistical significance was defined as p-value ≤ 0.05.

## Results

### MED24 expression is modulated in beta cells from T1D donors and NOD mice

We first examined *MED24* expression in pancreatic islet cells from donors with T1D using single-cell RNA sequencing data from the human pancreas analysis program (HPAP) (47–49). These data show that *MED24* expression is highest in beta cells from T1D donors compared to beta cells from non-diabetic donors, autoantibody-positive donors, or type 2 diabetes donors (Fig.1A). In contrast, there were no differences observed in *MED24* expression in alpha- or delta cells between donor groups (Fig. 1B and C).

**Figure 1.**
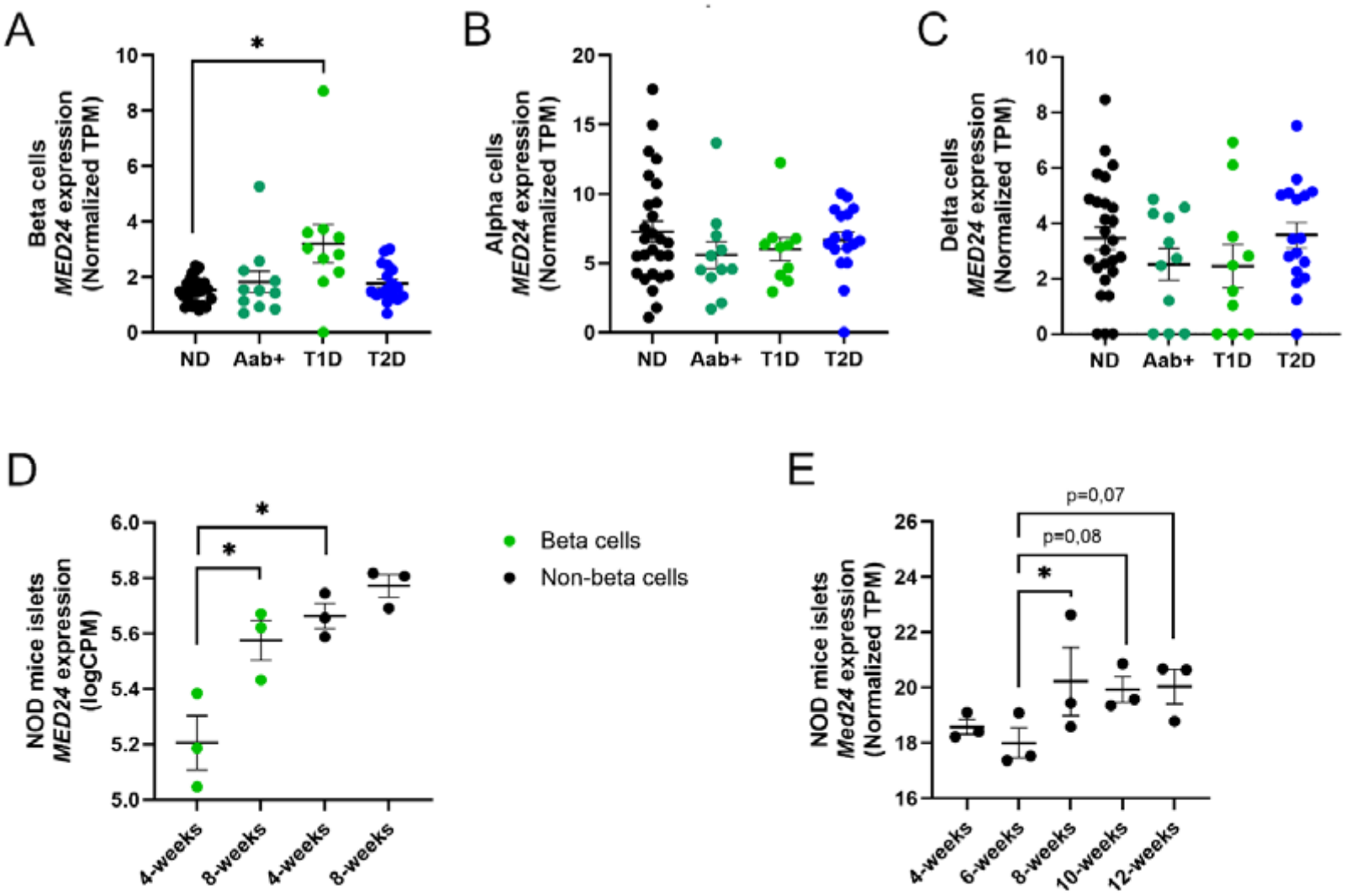
*MED24* expression in human and mouse islet cells from T1D donors and NOD mice. Human Pancreas Analysis Program (HPAP) data of *MED24* expression in A) beta-, B) alpha- and C) delta cells from non-diabetic (ND), antibody positive (Aab+), type 1 diabetes (T1D), and type 2 diabetes (T2D) donors. Data are transcripts per million (TPM) values. D) *Med24* expression (log counts per million, CPM) in beta cells and non-beta islet cells from NOD mice isolated from 4- and 8-week-old mice (n=3). E) *Med24* expression (TPM) in isolated islets from NOD mice of different ages (4-, 6-, 8-, 10-, and 12-week-old) (n=3). All data shown are mean ± SEM. * p≤0.05, unpaired Student’s t-test (A-D) or repeated measures one-way ANOVA (E).

We further took advantage of available bulk gene expression data from isolated islets sorted into beta cells and non-beta cells from female non-obese diabetic (NOD) mice, a widely used model of T1D, at 4- and 8 weeks of age (50). These data showed a progressive increase in *Med24* expression in beta cells from 4- to 8-week-old mice, which was not observed in the non-beta islet cells (Fig. 1D). Last, we accessed available bulk RNA sequencing expression data from whole isolated islets from female NOD mice of 4-, 6-, 8-, 10- and 12 weeks of age (51) and observed a progressive increase in *Med24* expression over time.

### Cytokines subtly modulate MED24 expression in human islets, EndoC-βH5, and INS-1E cells

Next, we investigated if *MED24* expression is modulated in human islets and beta-cell models in response to inflammation. Isolated human islets and rat INS-1E cells were exposed to a combination of IL-1β + IFNγ for up to 24 h. Human EndoC-βH5 beta cells were exposed to IFNγ alone, as this is the main cytotoxic cytokine on this cell model for up to 48 h (3). We found no effect on *MED24* gene expression in human islets when exposed to cytokines 24 h (Fig. 2A). Interestingly, however, we observed a small but significant increase in MED24 protein after 1 h, but not 24 h, of cytokine exposure (Fig. 2B). A decrease in *MED24* gene expression was observed in EndoC-βH5 cells following cytokine exposure for 8-, 16- and 24 h (Fig. 2C), but no effect was found at protein level (Fig. 2D). In INS-1E cells, *Med24* expression was increased after cytokine exposure for 24 h, however, no effect was found at the protein level (Fig. 2E and F).

**Figure 2.**
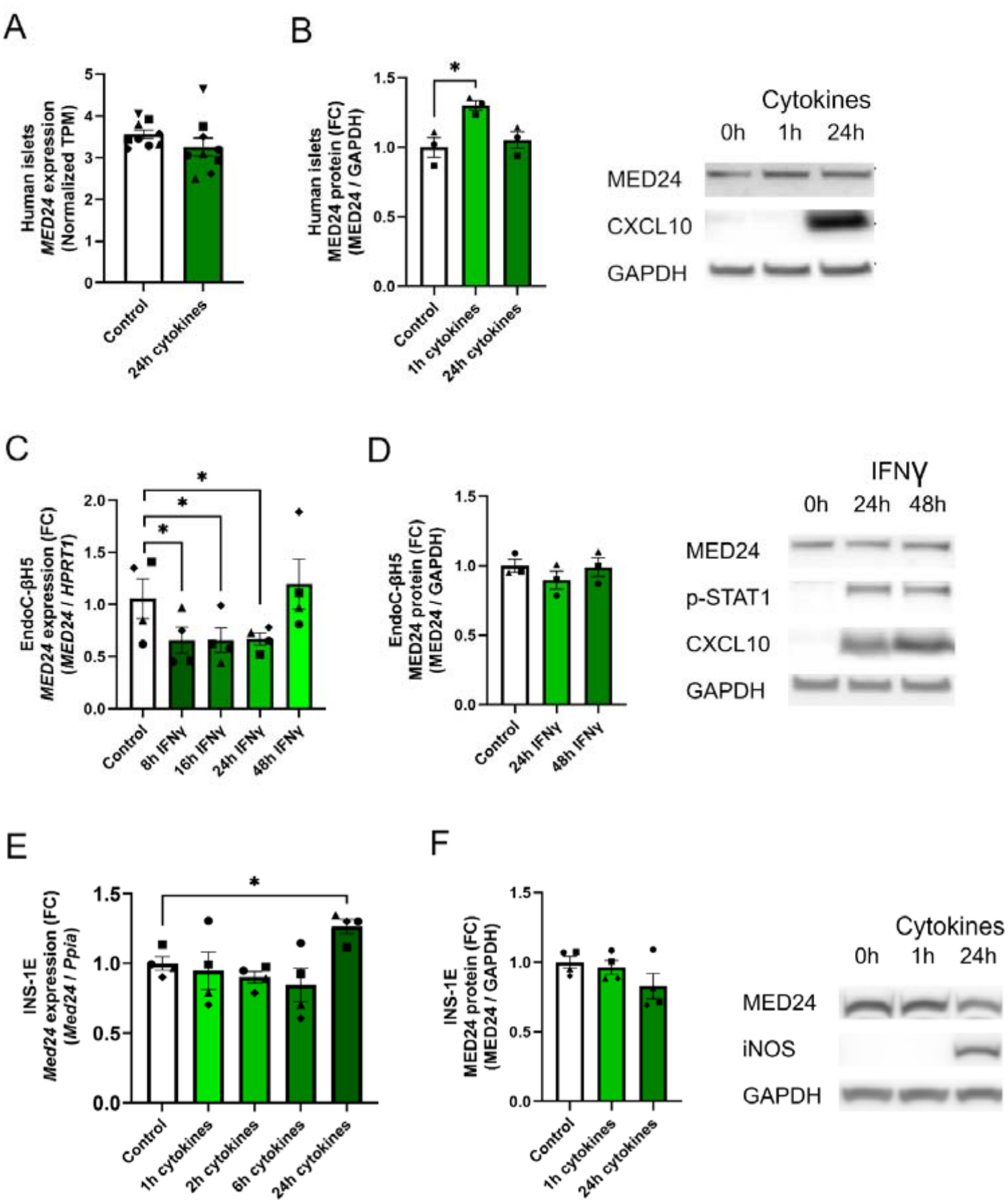
Cytokines modulate MED24 expression. A and B) MED24 mRNA and protein expression in human islets exposed to a combination of IL-1β (357pg/ml) and IFNγ (25ng/mlfor the indicated times measured by RNA sequencing (n=9) and western blotting (n=3). C and D) MED24 mRNA and protein expression in human EndoC-βH5 cells exposed to IFNγ (25ng/ml) for the indicated times by quantitative PCR (n=4) and western blotting (n=3). E and F) MED24 mRNA and protein expression in rat INS-1E cells exposed to a combination of IL-1β (30 pg/ml) and IFNγ (1 ng/ml) for the indicated times by quantitative PCR (n=4) and western blotting (n=3). All data shown are means ± SEM of fold change (FC) except for A.* p≤0.05, paired Student’s t-test (A) or repeated measures one-way ANOVA (B-E).

We used the Islet Regulome Browser (52) to investigate the genomic architecture around *MED24* and examine if there are any cytokine islet response elements (IRE) near the gene. The *MED24* promoter overlapped only with stable regulatory elements (SRE) and the *MED24* transcription start site was located within an islet enhancer hub (Supplementary Fig. S2). Around 40 kb upstream of *MED24* there is an open IRE and further upstream and downstream of *MED24*, a number of binding sites for beta-cell relevant transcription factors including PDX-1 and NKX6.1 are located.

Together, these data indicate that *MED24* gene expression is upregulated in beta cells from T1D donors and NOD mice during disease development, and that *MED24* expression is subtly modulated by proinflammatory cytokines in both human and rodent beta-cell models.

### MED24 knockdown diminishes cytokine-induced apoptosis in INS-1E cells

To examine if MED24 modulates the survival of beta cells, we first evaluated the effect of MED24 knockdown on cytokine-induced apoptosis in rat INS-1E cells using an siRNA-targeting *Med24* (siMED24) or a transfection control (siNEG). A knockdown efficiency of 72% was achieved at the RNA level assessed by qPCR (Fig. 3A) and further verified at the protein level with a knockdown efficiency of 50% assessed by western blotting (Fig. 3B). Then, investigating the role of MED24 on cytokine-induced cell death, we observed a consistent decrease in apoptosis by MED24 knockdown compared to siNEG transfected cells measured by caspase 3/7 activity (Fig. 3C), cleavage of caspase 3 protein (Fig. 3D), and cytoplasmic nucleosome levels (Fig. 3E). These results were further supported by decreased cytotoxicity in siMED24 quantified by extracellular cytoplasmic protease activity (Fig. 3F). Together, these data indicate a proapoptotic role of MED24 in rat INS-1E cells under inflammatory stress.

**Figure 3.**
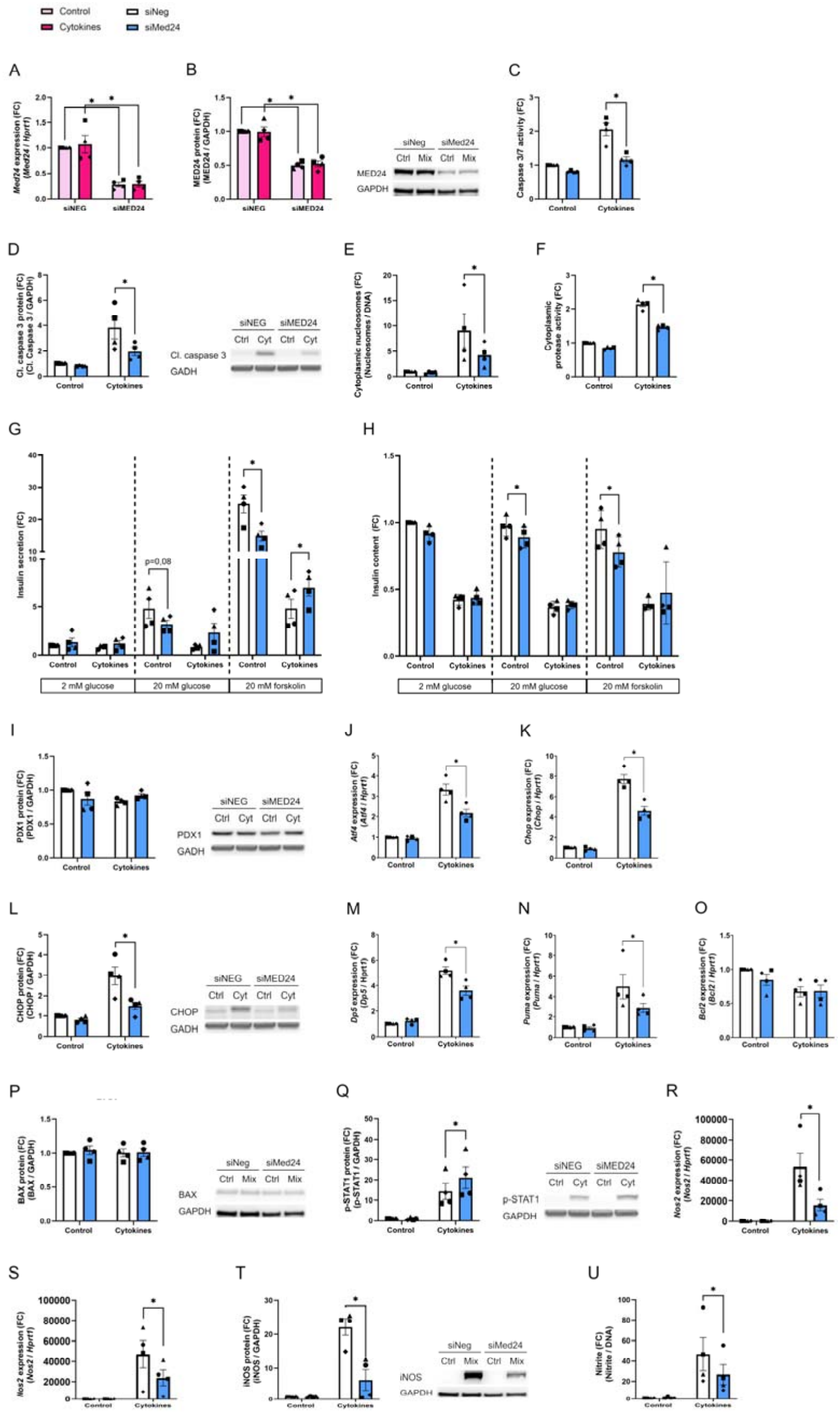
Functional effects of MED24 knockdown in rat INS-1E cells. INS-1E cells transfected with either a non-targeting siRNA (siNEG) or a *MED24*-specific (siMED24) siRNA (15 nM) were exposed to a combination of IL-1β (30 pg/ml) and IFNγ (1 ng/ml) for 20 h. A) and B) MED24 mRNA and protein expression by quantitative PCR (n=4) and western blotting (n=4). C), D) and E) apoptosis levels quantified by caspase 3/7 activity (n=4), cleaved caspase 3 protein (n=4) and cytoplasmic nucleosomes (n=4). F) Cytotoxicity was quantified by extracellular cytoplasmic protease activity (n=4). G) Beta-cell function evaluated by glucose- and forskolin-stimulated insulin secretion (n=4) with H) cellular insulin content in parallel (n=4). I) Protein expression of PDX1 by western blotting (n=4). Levels of the ER and mitochondrial stress markers J) *Atf4* (n=4), K) *Chop* (n=4), L) CHOP (n=4), M) *Dp5* (n=4), N) *Puma* (n=4), O) *Bcl2* (n=4), and P) BAX (n=4) measured by quantitative PCR or western blotting. Q) Protein expression of p-STAT1 by western blotting (n=4). *Nos2* expression in cells stimulated with cytokines for R) 6 h or S) 12 h by quantitative PCR (n=4), T) iNOS protein by western blotting (n=4) and U) nitrite concentration in the cell culture medium (n=4). All data shown are means ± SEM of fold change (FC). * p≤0.05, paired Student’s t-test.

### MED24 knockdown does not affect glucose-stimulated insulin secretion in INS-1E cells

We next asked if MED24 plays a role in beta-cell function by testing whether transfection with siMED24 affects GSIS in both untreated and cytokine-exposed INS-1E cells. No significant effects of MED24 knockdown on GSIS were found, however, there was a strong tendency of reduced insulin secretion by MED24 knockdown in response to high glucose (p=0,08) (Fig. 3G). Interestingly, MED24 knockdown significantly decreased forskolin-induced insulin secretion in untreated cells, whereas it increased forskolin-stimulated insulin secretion in cytokine-exposed cells (Fig. 3G). We also observed a reduction in the cellular content of insulin upon MED24 knockdown in cells exposed to high glucose with or without forskolin (Fig. 3H). In addition, no effects were observed of MED24 knockdown on the beta-cell-specific transcription factor pancreatic and duodenal homeobox 1 (PDX1) (Fig. 3I). Collectively, these results indicate that MED24 play a modulating role on cyclic adenosine monophosphate (cAMP)-induced insulin secretion in INS-1E cells.

### MED24 knockdown reduces cytokine-induced nitric oxide production and endoplasmic reticulum stress in INS-1E cells

To investigate putative underlying mechanisms of MED24’s proapoptotic role, we examined if MED24 knockdown affects the expression of key cell death and endoplasmic reticulum (ER)-stress markers in INS-1E cells. The results show that MED24 knockdown causes a significant decrease in the cytokine-induced proapoptotic ER stress markers activating transcription factor 4 (*Atf4*) and C/EBP homologous protein (*Chop*) (Fig. 3J and K) of which CHOP was confirmed at the protein level by western blotting (Fig. 3L). A significant decrease was also found in cytokine-induced upregulation of the mitochondrial proapoptotic markers death protein 5 (*Dp5*) and p53-upregulated modulator of apoptosis (*Puma*) gene expression upon MED24 knockdown INS-1E cells (Fig. 3M and 3N). In contrast, MED24 knockdown did not modulate the expression level of the anti-apoptotic marker B-cell lymphoma 2 (*Bcl2*) (Fig. 4O) or proapoptotic BCL2 associated X (BAX) at the protein level (Fig. 3P).

**Figure 4.**
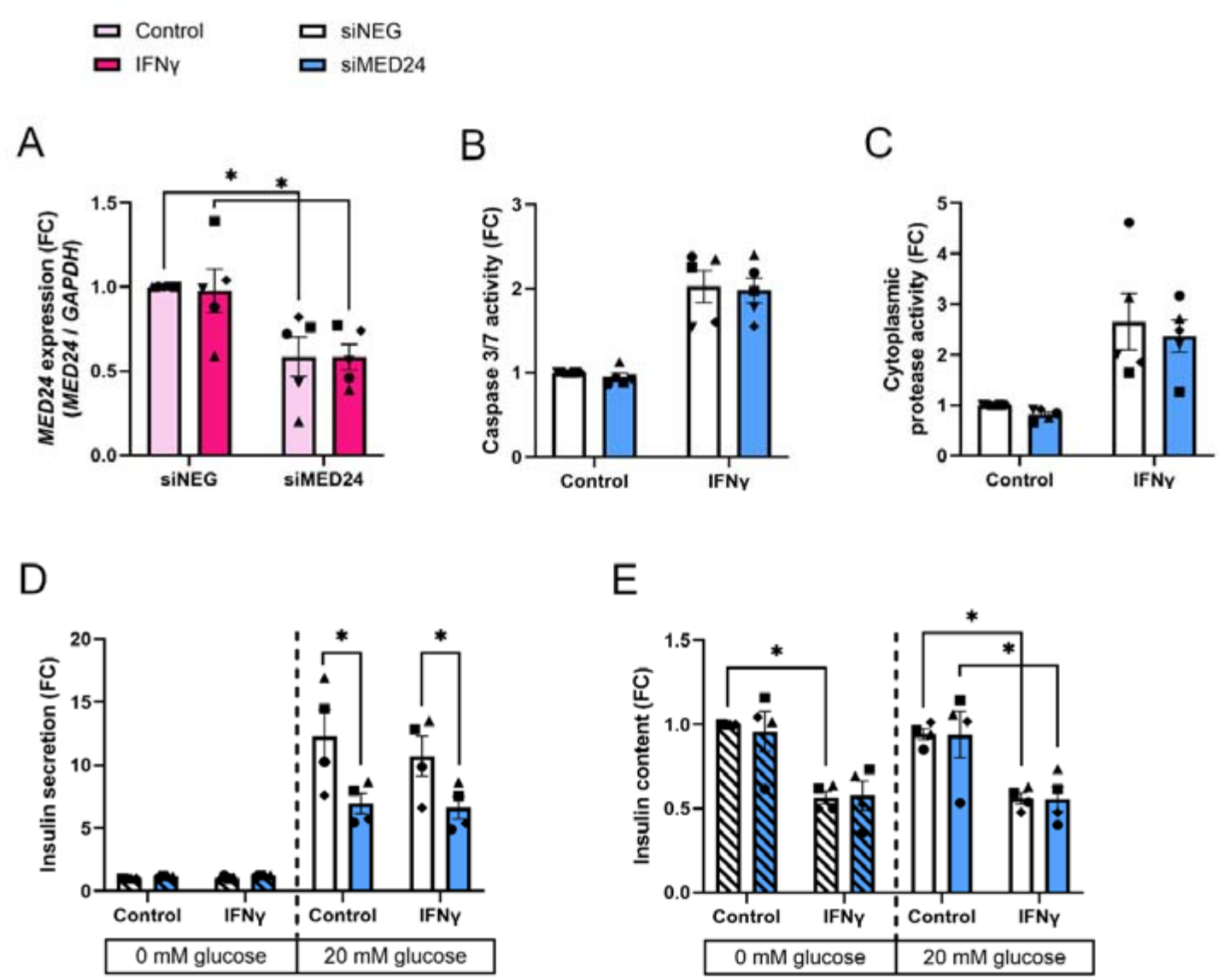
Functional effects of MED24 knockdown in human EndoC-βH5 cells. EndoC-βH5 cells transfected with either a non-targeting siRNA (siNEG) or a *MED24*-specific (siMED24) siRNA (30 nM) were exposed to IFNγ (25ng/ml) for 48 h. A) *MED24* mRNA expression by quantitative PCR (n=5). B) Apoptosis levels quantified by caspase 3/7 activity (n=5) and C) cell cytotoxicity levels quantified by extracellular cytoplasmic protease activity (n=5). D) Beta-cell function evaluated by glucose-stimulated insulin secretion (n=4) with E) cellular insulin content in parallel (n=4). All data shown are means ± SEM of fold change (FC). * p≤0.05, paired Student’s t-test.

We also investigated the protein level of phosphorylated STAT1 (p-STAT1) in INS-1E cells transfected with siMED24. Interestingly, we found that cytokine-induced p-STAT1 was augmented in cells with MED24 knockdown (Fig. 3Q) suggesting increased proximal IFNγ signaling.

As production of NO from inducible NO synthase (iNOS) precedes ER stress (56), we examined if MED24 knockdown is associated with altered NO signaling. We found a consistent reduction in cytokine-induced NO signaling in MED24 knockdown INS-1E cells compared to siNEG transfected cells, as shown by significantly lower expression levels of *Nos2* at 6- and 12 h of cytokine exposure (Fig. 4R and 4S), iNOS protein level after 20 h (Fig. 4T), and nitrite in the medium collected after 24 h (Fig. 4U). Collectively, these data suggest that the anti-apoptotic effect associated with MED24 knockdown correlates with reduced NO signaling, ER-stress, and mitochondrial death markers indicating these modulatory effects as the underlying mechanisms in rodent beta cells.

### MED24 knockdown has no effect on cytokine-induced cell death in EndoC-βH5 cells

Having established a proapoptotic role of MED24 in rat INS-1E cells, we next evaluated the role and function of MED24 in cytokine-exposed human beta cells. For this purpose, we transfected EndoC-βH5 cells with siMED24 or siNEG. An average knockdown efficiency of 42% was achieved at the RNA level (Fig 4A). This partial knockdown of *MED24* neither affected basal nor IFNγ-induced caspase 3/7 activity and cytotoxicity (Fig. 4B and C). These results suggest that MED24 may not have an apoptosis-regulatory effect in human beta cells, at least not at a measurable level under conditions where MED24 is only partially knocked down.

### MED24 knockdown reduces glucose-stimulated insulin secretion in EndoC-βH5 cells

Then, we investigated if MED24 plays a role in the regulation of EndoC-βH5 function by evaluating the effect of transfection with siMED24 on GSIS in both untreated and IFNγ-exposed EndoC-βH5 cells. We observed that GSIS was significantly diminished in siMED24-transfected cells compared to siNEG-transfected cells (Fig. 4D). The cellular content of insulin was not affected by siMED24 but was decreased by IFNγ exposure (Fig. 4E). These results indicate that MED24 is required for proper EndoC-βH5 cell function both under basal and inflammatory stress conditions.

### MED24 knockdown subtly modulates the transcriptome of EndoC-βH5 cells

To explore the transcriptional changes underlying the observed functional effects of MED24, we performed RNA sequencing on untreated and IFNγ-exposed (48 h) EndoC-βH5 cells with or without siNEG or siMED24 transfection. After filtering for low counts, between 18,232 and 18,406 genes were retained for the differential expression comparisons. As seen from the Volcano plots in Fig. 5A-C, IFNγ treatment induced strong transcriptional effects with 3,254 differentially expressed (DE) genes in non-transfected cells (1,800 upregulated and 1,454 downregulated in IFNγ), 3,411 DE genes in siNEG-transfected cells (1,827 upregulated and 1,584 downregulated in IFNγ) and 3,726 DE genes in siMED24-transfected cells (1,942 upregulated and 1,784 downregulated in IFNγ). Heatmaps of the top 50 DE genes for each transfection group are shown in Fig. 5 D-F. Venn diagrams show a substantial number of shared genes between all three transfection groups with 988 shared genes being downregulated in IFNγ-treated cells and 1,461 shared genes being upregulated by IFNγ (Fig. 5G and H).

**Figure 5.**
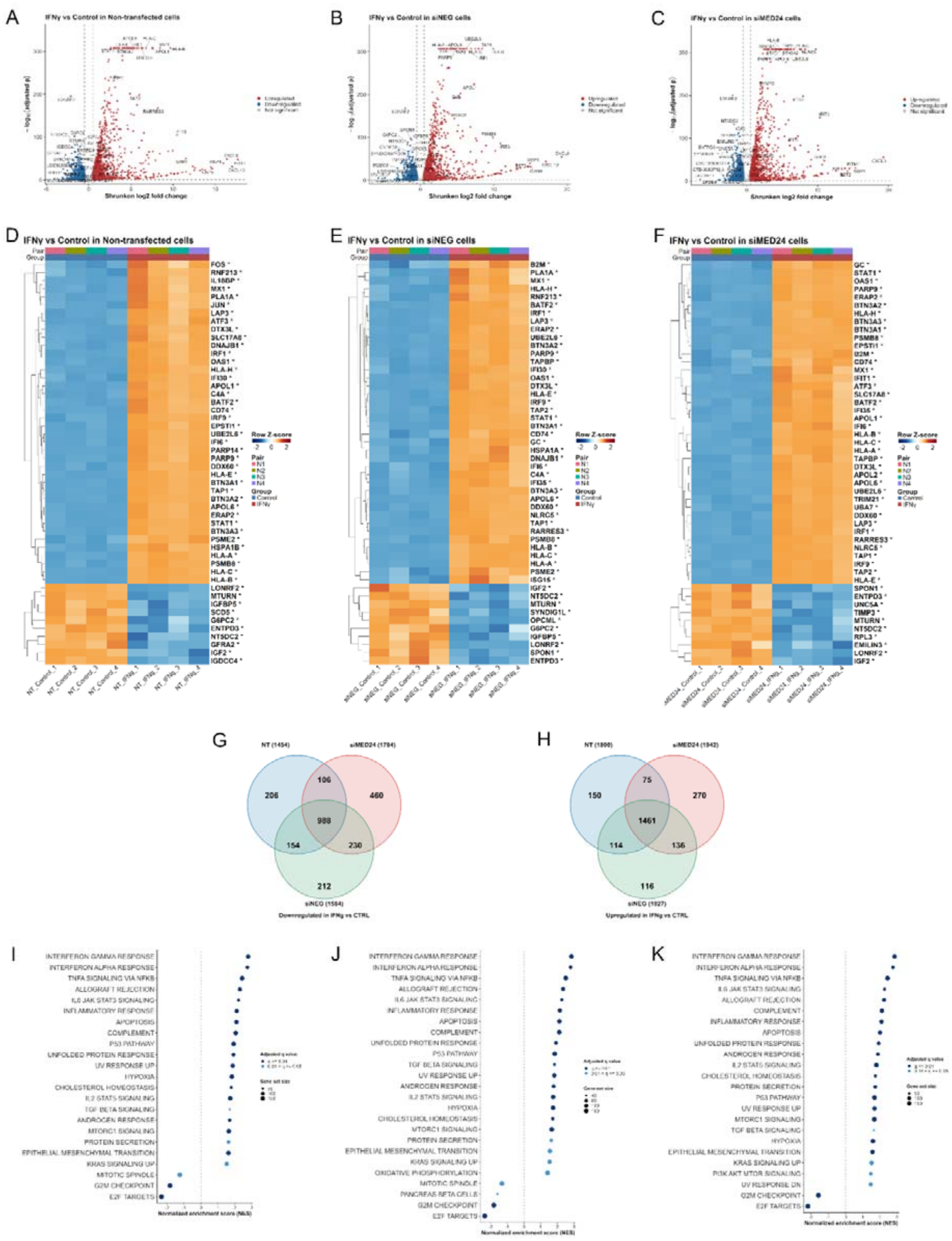
Effects of IFNγ exposure on the EndoC-βH5 transcriptome. EndoC-βH5 cells either non-transfected (NT) or transfected with 30 nM of non-targeting siRNA (siNEG) or *MED24*-targeting siRNA (siMED24) were left untreated (control) or exposed to IFNγ (25ng/ml) for 48 h followed by RNA sequencing (n=4). A-C, Volcano plots of the differential gene expression analysis (IFNγ treatment vs untreated cells) for each transfection condition are shown. D-F) Heatmaps of the top 50 differentially expressed genes in IFNγ-treated cells. G and H) Venn diagrams of differentially expressed genes in untreated control and IFNγ-treated cells across the transfection conditions. I-K) GSEA dot plots showing gene set categories increased or decreased by IFNγ across the transfection conditions. Significantly differentially expressed genes met both criteria of q < 0.05 and an absolute shrunken log_2_FC ≥ 0.5.

Hallmark gene set enrichment analysis (GSEA) showed positive normalized enrichment scores (NES) by IFNy exposure of 20, 21, and 22 gene sets in the three transfection groups, non-transfected, siNEG- and siMED24-transfected cells, respectively (Fig. 5I-K). The majority of these enriched gene sets or pathways were shared between the transfection groups and included ‘Interferon gamma response’, ‘Interferon alpha response’, ‘TNFA signaling via NFKB’, ‘Inflammatory response’, ‘Protein secretion’, and ‘Apoptosis’. Further, 3, 4, and 2 gene sets were identified with negative NES by IFNy-exposure in the non-transfected, siNEG- and siMED24-transfected cells, respectively. The ‘E2F targets’ and ‘G2M checkpoint’ gene sets were common across all three transfection groups. The ‘Mitotic spindle’ gene set reached significance in non- and siNEG-transfected cells, however, not in siMED24-transfected cells. The ‘Pancreas beta cells’ gene set reached significance only in siNEG-transfected cells, not in non- and siMED24-transfected cells.

Next, we performed a DE analysis comparing siMED24-transfected cells (untreated and IFNγ-treated) with siNEG-transfected cells. Volcano plots and GSEA for the comparisons are shown in Fig. 6A-D. Only one gene, NADH:ubiquinone oxidoreductase subunit A1 (*NDUFA1*), was DE between untreated siNEG- and siMED24-transfected cells, being upregulated in siMED24-transfected cells (Fig. 6A). The GSEA found 9 significant gene sets with a positive NES in the untreated siMED24 group including ‘Glycolysis’, ‘Oxidative phosphorylation’, ‘E2F targets’, ‘MYC targets V1’, and ‘MTORC1 signaling’ (Fig. 6B). Further, 3 gene sets with a negative NES were identified including ‘Pancreas beta cells’ (Fig. 6B). When exposed to IFNγ, only *RPS10-NUDT3* (ribosomal protein S10-nudix hydrolase 3) was DE, being downregulated in siMED24-transfected cells (Fig. 6C). The GSEA found 6 gene sets upregulated by siMED24 transfection and IFNγ exposure including ‘Interferon gamma response’, ‘Interferon alpha response’, ‘E2F targets’, ‘G2M checkpoints’, and ‘Mitotic spindle’ gene sets (Fig. 6D). Four gene sets with a negative NES were identified including ‘Glycolysis’ and ‘TNFa signaling via NFkB’ (Fig. 6D).

**Figure 6.**
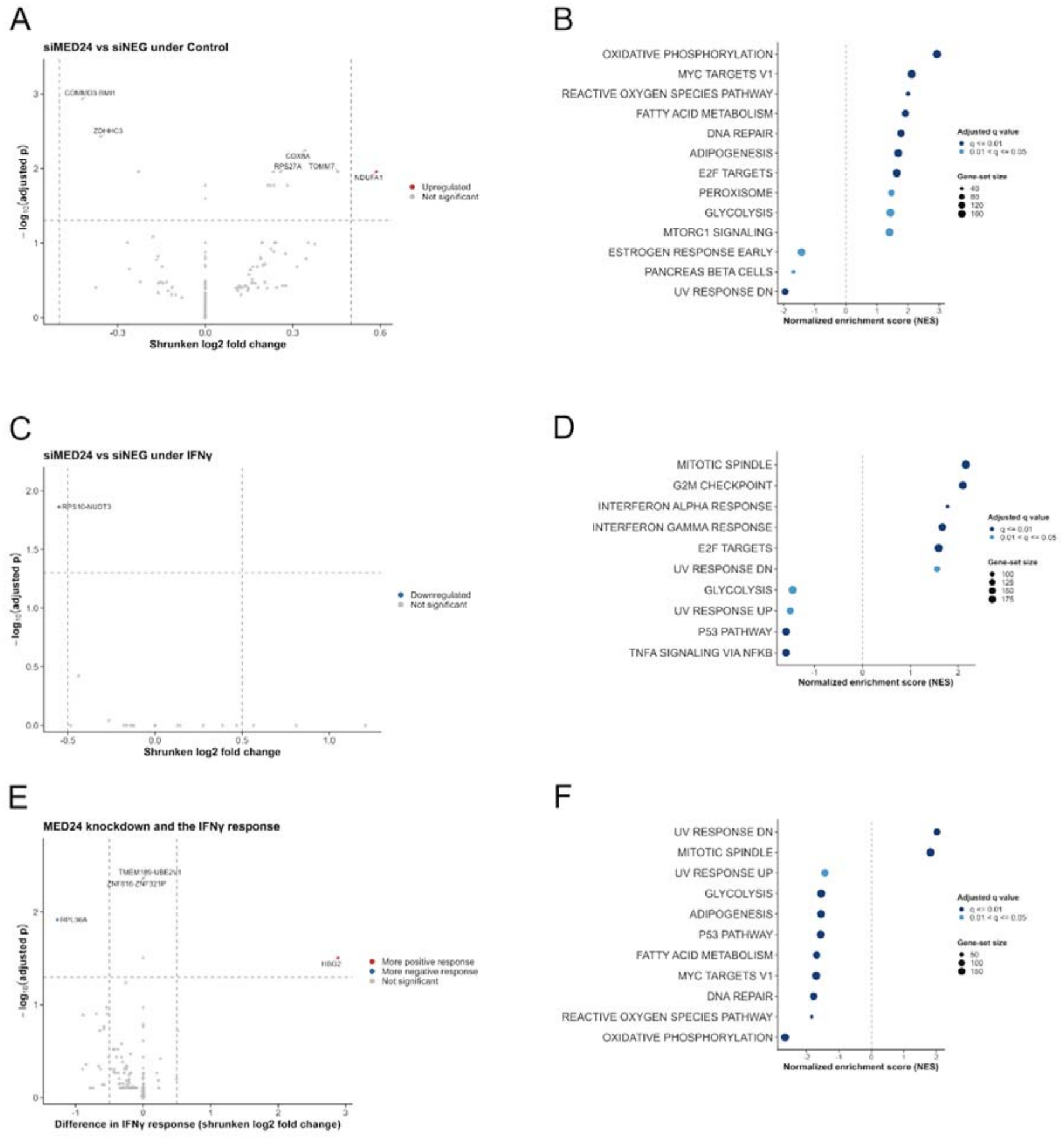
Effects of MED24 knockdown on the EndoC-βH5 transcriptome. EndoC-βH5 cells either transfected with 30 nM non-targeting siRNA (siNEG) or *MED24*-targeting siRNA (siMED24) were left untreated or exposed to IFNγ (25ng/ml) for 48 h. A and C) Volcano plots of the differential gene expression analysis of siMED24 vs siNEG (untreated (A) or IFNγ-treated (C)). B and D) Corresponding GSEA dot plots of gene set categories enriched toward siNEG or siMED24 transfections. E) Volcano plot of the interaction analysis of the transcriptional response to IFNγ treatment. F) Corresponding GSEA results of gene set categories enriched toward more negative or positive IFNγ responses in siMED24-transfected cells. Significantly differentially expressed genes met both criteria of q < 0.05 and an absolute shrunken log_2_FC ≥ 0.5.

Finally, an interaction analysis was performed testing whether the IFNγ-induced transcriptional response changed with MED24 knockdown. It identified two genes: hemoglobin subunit gamma 2 (*HBG2*) which showed a more positive response to IFNγ, and ribosomal protein L36A (*RPL36A*) which showed a more negative IFNγ response to siMED24 knockdown (Fig. 6E). GSEA showed significant differences in the IFNγ response by siMED24 transfection in 2 gene sets with a positive NES, ‘UV response DN’ and ‘Mitotic spindle’, and 9 gene sets with a negative NES including ‘Oxidative phosphorylation’, ‘Glycolysis’, ‘MYC targets V1’, and ‘UV response up’ (Fig. 6F).

All together, these results show that IFNγ, as expected, induces profound transcriptional changes in EndoC-βH5 cells and that MED24 exerts subtle and selective regulatory effects on gene expression in these cells.

### MED24 knockdown decreases IFNγ-induced secretion of cytokines and chemokines from EndoC-βH5 cells

Finally, we asked if MED24 affects the secretion of inflammatory factors from cytokine-exposed EndoC-βH5 cells. To address this, we investigated the secretion profile from siMED24-transfected EndoC-βH5 cells by quantifying the concentrations of 19 cytokines and chemokines released to the cell culture medium by MSD multiplexing technology. Of the 19 measured, 14 were within detection range and the data show a significant decrease in IFNy-induced IL-8 (Fig. 7A) and eotaxin (Fig. 7B) secretion from siMED24-transfected cells. In addition, tendencies of reduced IFNy-induced IL-4 (p=0,08) (Fig. 7D) and macrophage inflammatory protein 1 (MIP-1)-α (p=0,07) secretion were seen (Fig. 7E). siMED24 transfection had no modulatory effects on the remaining measued factors (Fig. 7C and F-N). These findings suggest that MED24 contributes to the secretion of specific pro-inflammatory factors from human beta cells under inflammatory stress which could aggravate local islet inflammation in situ.

**Figure 7.**
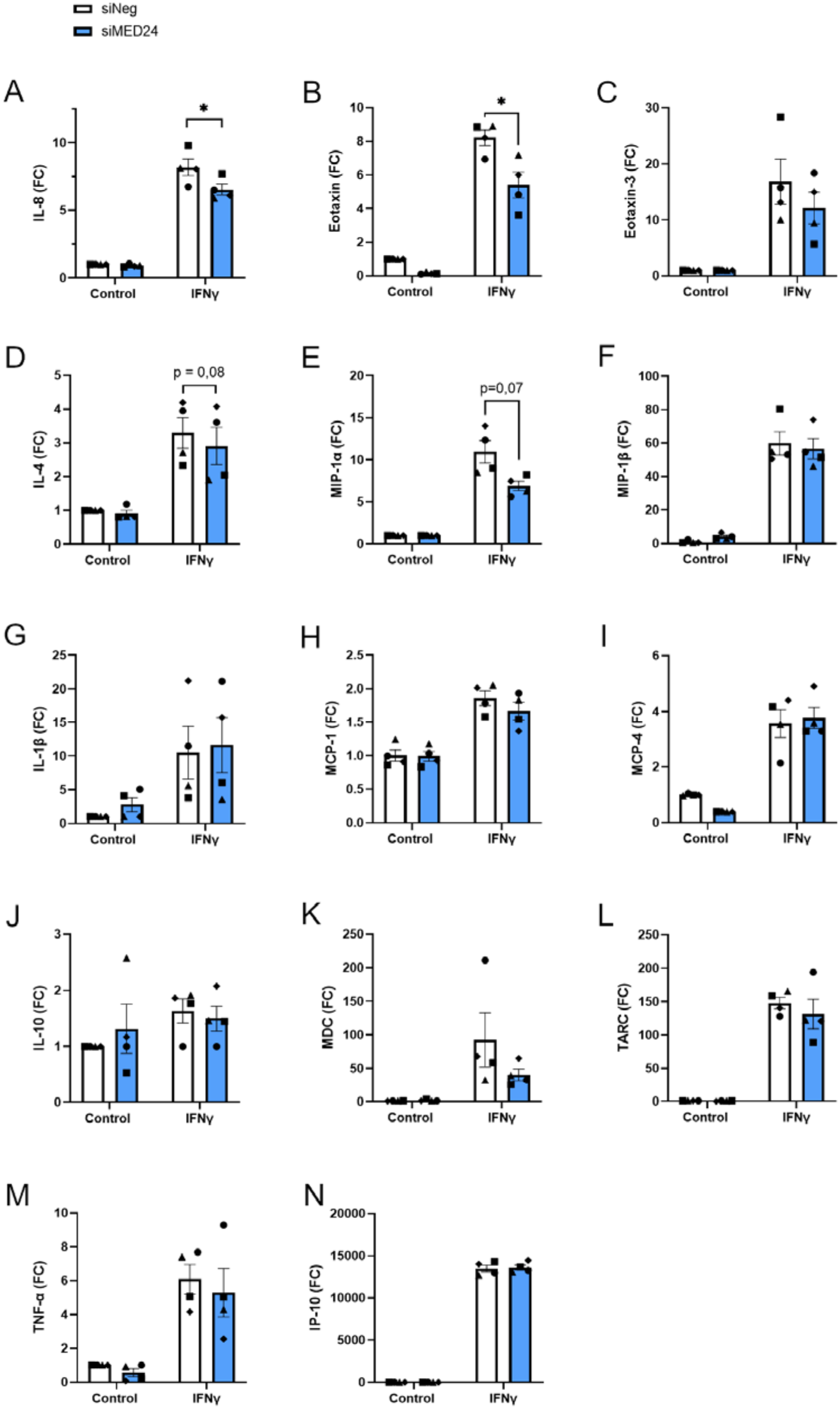
Effects of MED24 knockdown on IFNγ-induced cytokine and chemokine secretion from EndoC-βH5 cells. EndoC-βH5 cells transfected either a non-targeting siRNA (siNEG) or a *MED24*-specific (siMED24) siRNA (30 nM) were exposed to IFNγ (25ng/ml) for 48 h. Quantification of A) IL-8, B) eotaxin, C) eotaxin-3, D) IL-4, E) MIP-1α, F) MIP-1 β, G) IL-1β, H) MCP-1, I) MCP-4, J) IL-10, K) MDC, L) TARC, M) TNF-α, and N) IP-10 in culture media (n=4). All data shown are means ± SEM of fold change (FC). * p≤0.05, paired Student’s t-test.

## Discussion

In this study, we investigated the functional role of the putative T1D candidate gene *MED24* in beta cells relevant for inflammation- and immune-mediated beta-cell destruction in T1D. *MED24* expression was upregulated in beta cells from T1D patients and NOD mice during disease development and was modulated, albeit modestly, by proinflammatory cytokines in human and rodent beta-cell models.

Functionally, we found MED24 to be linked to cytokine-induced apoptosis, stress signaling, secretion of proinflammatory factors, and the insulin secretory capacity thereby shedding new light on MED24 and the mediator complex’s role in beta cells under inflammatory conditions.

### MED24 and beta-cell death

In INS-1E cells, MED24 knockdown reduced cytokine-induced cell death, accompanied by diminished iNOS expression, NO production, ER stress, and mitochondrial apoptosis markers. These pathways are well-established mediators of cytokine-induced beta-cell death (1), identifying MED24 as a proapoptotic factor under inflammatory conditions. This is consistent with a Drosophila study in which deleterious MED24 mutations inhibited caspase activation and programmed cell death during salivary gland remodeling (22). MED24 has also been implicated in dysregulation of cell growth control in cancer, including lung and breast carcinoma. Further, MED24 is highly expressed in various breast cancer cell lines (34,35) consistent with findings that MED24 promotes tumor cell growth in human cancer cell lines (33,34). In addition, high MED24 expression was found associated with poorer patient outcomes (33). Although these studies concern cell proliferation rather than cell death, they underscore that MED24 is a potent transcriptional regulator of cell fate.

Regardless of this assumption, MED24 did not affect cytokine-induced apoptosis or cytotoxicity in EndoC-βH5 cells. This may reflect species difference with inherited lower cytokine sensitivity seen in human beta cells (57). Based on our previous study demonstrating that EndoC-βH5 cells are almost exclusively responsive to IFNγ and not IL-1β or TNFα (3), the two beta-cell models received unique cytokine treatments, i.e., INS-1E cells were exposed to IL-1β + IFNγ whereas EndoC-βH5 cells were exposed to IFNγ alone. This discrepancy in cytokine conditions may result in different dependencies of MED24 for mediating cell death in the two model systems. Further, we cannot exclude that the more partial knockdown efficiency in EndoC-βH5 cells was insufficient to reveal an effect.

The findings from the Islet Regulome Browser showed that the *MED24* promoter overlapped only with SRE’s, which are stable elements accessible regardless of cytokine exposure. This suggests that *MED24* expression is not directly governed by cytokine-induced chromatin remodeling. Moreover, the *MED24* transcription start site appeared to fall within an islet enhancer hub, a constitutive islet regulatory feature, predicting a role of MED24 in basal islet function, such as insulin secretion, rather than in the inflammatory response e.g. apoptosis.

Despite this, our RNA sequencing analysis of siMED24-transfected EndoC-βH5 cells showed significant enrichment of genes sets involved in cell proliferation and cellular stress. The ‘MYC targets V1’, ‘E2F targets’ and ‘MTORC1 signaling’ gene sets were enriched in siMED24 transfected cells when untreated, and ‘E2F targets’, ‘G2M checkpoint’ and ‘Mitotic spindle’ when cytokine-stimulated, showing indications of increased beta-cell proliferation and growth upon knockdown. E2 factor (E2F) transcription factors regulate cell cycle progression and proliferation (58). In beta cells E2F1 overexpression stimulated beta-cell function and proliferation in mice (59). Beta-cell-specific E2F1 deficiency in mice impaired beta-cell function and identity (60,61) and in addition regulated glucagon-like peptide 1 (GLP-1) receptor signaling (61). The mechanistic target of rapamycin complex 1 (mTORC1) is known to regulate cell growth and metabolism, whereas the specific role of mTORC1 in beta cells is under debate. It is widely agreed that it plays an important function in regulation of both beta-cell function, proliferation and maturation with most evidence showing positive effects of mTORC1 (62,63). It was suggested that increased mTORC1 activity short-term positively regulates beta-cell proliferation and function whereas long-term increased mTORC1 activity negatively regulates beta-cell proliferation and function (63). Interestingly, mTORC1 have been shown to phosphorylate and thereby activate beta-cell transcription factor PDX1 (64), but, our results showed effect of MED24 knockdown on PDX1 expression in INS-1E cells.

MYC Proto-Oncogene, BHLH Transcription Factor (MYC) signaling have previously been shown to positively regulate cytokine-induced beta-cell apoptosis in INS-1 cells (65) and c-MYC overexpression in mice promoted beta-cell proliferation and apoptosis (66).

Interestingly, the ‘Interferon gamma response’ and ‘Interferon alpha response’ were also enriched in siMED24-transfected cells when cytokine stimulated, indicating a higher sensitivity to IFNγ when MED24 is suppressed. In support, the interaction analysis showed a stronger effect of IFNγ by MED24 knockdown on the general stress-related gene sets ‘UV response DN’ and ‘UV response UP’.

These findings emphasize that MED24 could potentially play a role in beta-cell proliferation and death in T1D. More studies are needed to clarify whether MED24 regulates apoptosis in human beta cells. For instance, it would be interesting to see if deletion of MED24 by e.g. CRISPR-Cas9-mediated MED24 knockout will yield more profound gene transcriptional changes and modulate human beta-cell survival.

### MED24 and beta-cell cytokine signaling

Somewhat surprising, MED24 knockdown increased p-STAT1 levels in cytokine-exposed INS-1E cells despite reducing downstream signaling, e.g., iNOS, and cell death. This indicates that MED24, as anticipated, acts downstream of STAT1 activation, at the transcriptional level, consistent with its role in the Mediator complex. The reason behind increased STAT1 activation determined by p-STAT1 levels is unclear but a plausible explanation could be loss of cytokine-induced negative feedback mechanisms, such as induction of suppressor of cytokine signaling (SOCS)-1 and SOCS3, which inhibit Janus kinases thereby limiting STAT1 phosphorylation (67). We propose that insufficient SOCS1/3 upregulation in MED24 knockdown cells allows prolonged STAT1 activation but key downstream gene targets of STAT1 are not induced due to suppressed MED24-dependent mediator complex activity. Interestingly, MED24 interacts with the STAT1 C-terminal transactivation domain, which is required for recruitment of MED24 and MED1 to the IFN regulatory factor (IRF)-1 and IRF8 promoters upon IFNγ stimulation in bone marrow derived macrophages (68). In addition, MED24 has been identified to negatively regulate NFκB signaling by an optical screen in a pooled library of mammalian cells (69). These findings are interesting in relation to beta-cell killing in T1D as STAT1 and NFκB are known to be important regulators of cytokine-induced beta-cell dysfunction and death (9,10).

### MED24 and the beta-cell cytokine/chemokine secretion

Inflamed beta cells secrete numerous cytokines and chemokines thereby contributing to aggravation of islet inflammation (2). We showed that MED24 selectively modulated a small subset of cytokine-induced secreted factors in EndoC-βH5 cells. MED24 knockdown significantly reduced the secretion of IL-8, consistent with increased *MAPKBP1* expression in the RNA sequencing analysis as MAPKBP1 is a negative regulator of IL-8 secretion (70). IL-8 is a potent chemokine that recruits neutrophils, macrophages, and cytotoxic T cells, and IL-8 upregulation in cultured human islets has been associated with loss of mature beta-cell identity (71). We also observed reduced eotaxin secretion and a tendency for diminished MIP-1α secretion in siMED24-transfected EndoC-βH5 cells. Eotaxin has been implicated in T1D susceptibility in BioBreeding diabetes-prone rats (72), and elevated MIP-1α is associated with development of insulitis and diabetes in NOD mice (73).

siMED24-transfected cells also tended to have reduced secretion of the anti-inflammatory cytokine IL-4, which has anti-apoptotic effects in beta cells (74,75). Another study found that IL-4 reduced immune infiltration in human islets and interestingly impaired GSIS in only islets from non-diabetic but not T2D donors (76). Overall, these results suggest that MED24 is involved in the regulation of the beta-cell inflammatory secretome thereby possibly modulating islet inflammation in T1D.

### MED24 and beta-cell function

Our data provide evidence for a role of MED24 in beta-cell function as we found that knockdown of MED24 modulated glucose- and forskolin-stimulated insulin secretion in EndoC-βH5 and INS-1E cells, respectively. Overall, from the GSIS experiments we found that MED24 is required for proper beta-cell function. This is supported at the transcriptional level as we found enrichment of the ‘Pancreatic beta cells’ gene set in the siNEG-transfected cells inferring that EndoC-βH5 cells may partially lose the beta-cell phenotype when lacking MED24. This is indirectly supported by the interaction analysis showing a more negative effect of IFNγ on the gene sets ‘Glycolysis’ and ‘Oxidative phosphorylation’ by siMED24. In other words, MED24 knockdown amplified the suppressive effect of IFNγ on these pathways which could perturb glucose metabolism and, hence, hamper beta-cell function.

Although our data suggest MED24 as a putative important regulator of beta-cell function, more studies are needed to clarify the exact role and function including the underlying mechanisms.

## Conclusions

In summary, our findings suggest that MED24 is involved in the regulation of beta-cell function and cytokine-induced beta-cell death, stress signaling, and proinflammatory cytokine secretion. This study therefore highlights that more studies addressing the functional effects of individual MED subunits are warranted to shed further light on the role of the mediator complex in beta cells.

## Acknowledgements

This work is dedicated to the memory of MCBP who tragically passed away from cancer during the study.

We would like to thank Helle Fjordvang for excellent technical assistance, and Nils Billestrup for helpful scientific input and discussions.

This manuscript used data acquired from the database (https://hpap.pmacs.upenn.edu/) of the Human Pancreas Analysis Program (HPAP; RRID:SCR_016202; PMID: 31127054; PMID: 36206763). HPAP is part of a Human Islet Research Network (RRID:SCR_014393) consortium (UC4-DK112217, U01-DK123594, UC4-DK112232, and U01-DK123716).

This study was supported by funding from the Novo Nordisk Foundation (grant no. NNF22OC0078476)

## Author contributions

JS, MCBP, and ABJ conceptualized the study and designed the experiments. CABS contributed to data acquisition. MK performed the RNA sequencing analysis. ABJ analyzed the data and drafted the first version of the manuscript. Writing, review, and editing were done by ABJ and JS. MK, CABS, SK, and JJ reviewed the manuscript and contributed with critical scientific input and approved the final version. The authors declare no relevant conflicts of interest.

## List of abbreviations

ATF4: Activated transcription factor 4
CHOP: C/EBP homologous protein
CST: Cell signaling technology
DE: Differentially expressed
DP5: Death protein 5
ER: Endoplasmic Reticulum
GSEA: Gene set enrichment analysis
GSIS: Glucose-stimulated insulin secretion
IFN: Interferon
IL: Interleukin
iNOS: Inducible nitric oxide syntase
MED: Mediator complex
NFκB: Nuclear factor kappa-light-chain-enhancer of activated B cells
NO: Nitric oxide
NOD: Non-obese diabetes
p-STAT1: Phosphorylated STAT1
PUMA: p53 upregulated modulator of apoptosis
qPCR: Quantitative polymerase chain reaction
SEM: Standard error of the mean
siMED24: siRNA targeting *Med24* or *MED24*
siNEG: Transfection control using a non-targeting siRNA
STAT1: Signal transducer and activator of transcription 1
T1D: Type 1 diabetes

