## Supplementary Methods S1 for "MED24, a subunit of the mediator complex, exerts proapoptotic, proinflammatory, and insulin-secretory functional effects in human and rodent beta-cell models"

MED24 RNA sequencing analysis

### S1 Experimental design and samples

The analysis included non-transfected, siNEG- and siMED24-transfected EndoC-βH5 cells, each with and without IFNγ stimulation. We analysed 24 libraries, with four samples in each of the six groups. Each of the five pairwise comparisons used eight samples arranged in four matched experimental pairs. The interaction analysis used the 16 transfected libraries from four complete experimental blocks.

Sample identifiers, transfection groups and cytokine conditions were checked against the analysis sample map. The five pairwise comparisons and their contrasts are listed in Supplementary Table S1. For the interaction model, each block contained siNEG and siMED24 samples under both CTRL and IFNγ.

Supplementary Table S1 Paired differential expression comparisons in EndoC-βH5 cells

| No | Subset | Contrast |
| --- | --- | --- |
| 1 | Non-transfected cells | IFNγ vs Control |
| 2 | siNEG cells | IFNγ vs Control |
| 3 | siMED24 cells | IFNγ vs Control |
| 4 | Control condition | siMED24 vs siNEG |
| 5 | IFNγ condition | siMED24 vs siNEG |

### S2 Transcript reference and Salmon Index

A Salmon index was built from human GRCh38 transcript sequences and genomic decoy sequences using a k-mer length of 31 (Salmon 1.10.2; Patro et al., 2017). The decoy sequences help distinguish reads arising from annotated transcripts from reads that may originate elsewhere in the genome.

### S3 Read processing and transcript quantification

Sequencing reads were processed using nf-core/rnaseq 3.19.0 (Ewels et al., 2020), managed by Nextflow 25.04.4 (Di Tommaso et al., 2017), on Computerome. Singularity 3.8.0 provided a consistent software environment. A sample sheet linked the sequencing files to their sample identifiers.

Transcript abundance was estimated using Salmon and the custom GRCh38 reference index described above. The analysis used Salmon quantification outputs and merged gene-level count and effective-length tables for gene-level analyses. TPM values were used for descriptive expression plots.

### S4 Gene-level estimates and sample quality control

Salmon estimates were combined at the gene level using the supplied transcript-to-gene map. The merged count and effective-length tables contain 29,607 genes, derived from 87,004 transcript IDs. Gene-level counts and effective lengths were used for DESeq2; TPM values were used for descriptive summaries and plots.

Sample quality was assessed using estimated gene-count library sizes, detected-gene counts and principal component analysis (PCA). The overall PCA used variance-stabilized expression values for the 500 most variable genes across all 24 libraries.PCA output, PC1 and PC2 explained 88% and 6% of the variance, respectively (Figure S1).

For each pairwise comparison, genes were retained if they had at least five counts in at least two of the eight libraries. The heatmaps show variance-stabilized expression values as row Z-scores, with samples arranged by comparison pair. Labels identify the experimental group and pair.

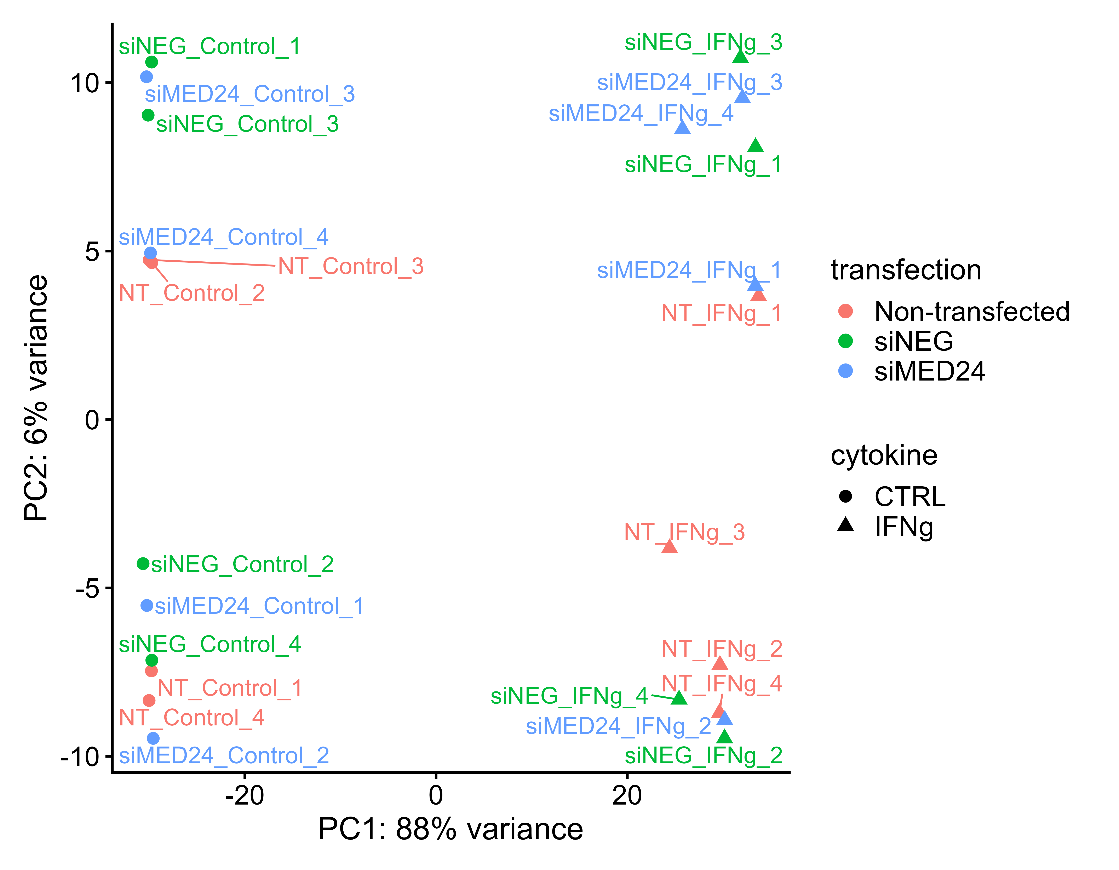

Figure S1. principal component analysis of gene expression across 24 libraries. Each point represents one library. Colours indicate transfection group: non-transfected, siNEG or siMED24; shapes indicate CTRL or IFNγ. PC1 and PC2 explain 88% and 6% of the variance, respectively. Samples separate primarily by cytokine treatment along PC1.

### S5 Paired differential gene expression analysis

Differential expression was analysed separately for the five pairwise comparisons using DESeq2 (Love et al., 2014). The design was ~ pair + cytokine for IFNγ versus CTRL within each transfection group and ~ pair + transfection for siMED24 versus siNEG within each cytokine condition. Each comparison included four matched experimental pairs. Genes were retained if they had at least five counts in at least two of the eight libraries.

Differences in expression were assessed using two-sided Wald tests. P values were adjusted for multiple testing using the Benjamini–Hochberg procedure within each comparison. Fold-change estimates were shrunk using apeglm (Zhu et al., 2019) to reduce the influence of uncertain estimates, particularly for genes with low counts. Where this procedure failed, the original fold-change estimates were retained.

Genes were highlighted as meeting both reporting criteria when the adjusted p-value was < 0.05 and the absolute shrunken log₂ fold change was ≥ 0.5. The Wald test evaluates whether the underlying log₂ fold change differs from zero; the fold-change cutoff is applied afterward as an effect-size reporting threshold. Genes without an adjusted p-value were not counted as significant. Benjamini–Hochberg correction was performed separately for each comparison.

Volcano plots show the shrunken log₂ fold change against −log₁₀(adjusted p-value). Both unshrunk and shrunken effect estimates were exported; p-values are from the original Wald tests.

In the three IFNγ-versus-CTRL comparisons, 7,399, 7,390 and 8,389 genes had adjusted p < 0.05 in non-transfected, siNEG and siMED24 cells, respectively; 3,254, 3,411 and 3,726 also met the fold-change reporting threshold. In the siMED24-versus-siNEG comparisons, 14 genes under CTRL and one under IFNγ had adjusted p < 0.05. One gene in each comparison met both criteria: NDUFA1 under CTRL and RPS10-NUDT3 under IFNγ.

### MED24 × IFNγ interaction

The interaction was tested in the 16 transfected libraries using the model ~ block + transfection * cytokine, with siNEG and CTRL as reference levels. The interaction coefficient estimates the IFNγ response in siMED24 minus the IFNγ response in siNEG. Positive values indicate a more positive response with knockdown; negative values indicate a more negative response.

Of 18,890 genes with adjusted p-values in the interaction model, six had adjusted p < 0.05 and two also met the fold-change reporting threshold. RPL36A showed a more negative IFNγ response and HBG2 a more positive response with knockdown.

### S6 Functional enrichment analysis

#### Hallmark gene set enrichment analysis

Hallmark gene set enrichment analysis (GSEA) used human MSigDB Hallmark gene sets obtained with msigdbr (Liberzon et al., 2015) and the fgseaMultilevel function (Korotkevich et al., 2021). Analyses covered all five pairwise comparisons and the MED24 × IFNγ interaction.

Genes were ranked by their signed DESeq2 Wald statistic, so enrichment could capture coordinated expression changes without restricting the analysis to individually significant genes. One entry per gene symbol was retained. Gene sets with 15–500 genes represented in the ranking were tested.

Positive normalized enrichment scores (NES) indicate enrichment toward the first group named in a pairwise contrast, or toward a more positive IFNγ response with knockdown in the interaction. Negative NES indicate the reverse. Pathway p-values were adjusted using the Benjamini–Hochberg procedure separately for each contrast. The three IFNγ comparisons had 23, 25 and 24 significant Hallmark sets, respectively, with 22 shared, including positive enrichment of IFNγ response, IFNα response and TNFα signalling via NF-κB, and negative enrichment of E2F targets and the G2M checkpoint. The interaction identified 11 significant sets; oxidative phosphorylation showed the strongest enrichment toward a more negative IFNγ response with knockdown (NES −2.66; adjusted p = 1.04 × 10⁻¹⁷).

### S7 Expression plots and heatmaps

MED24 expression was summarized as TPM for each of the six groups. Figure S2 shows the mean ± standard deviation and individual library values. The group means ± standard deviations were 32.25 ± 2.67 and 26.15 ± 1.70 TPM in NT CTRL and IFNγ; 32.70 ± 3.25 and 27.91 ± 1.96 TPM in siNEG; and 20.29 ± 3.49 and 18.68 ± 2.19 TPM in siMED24.

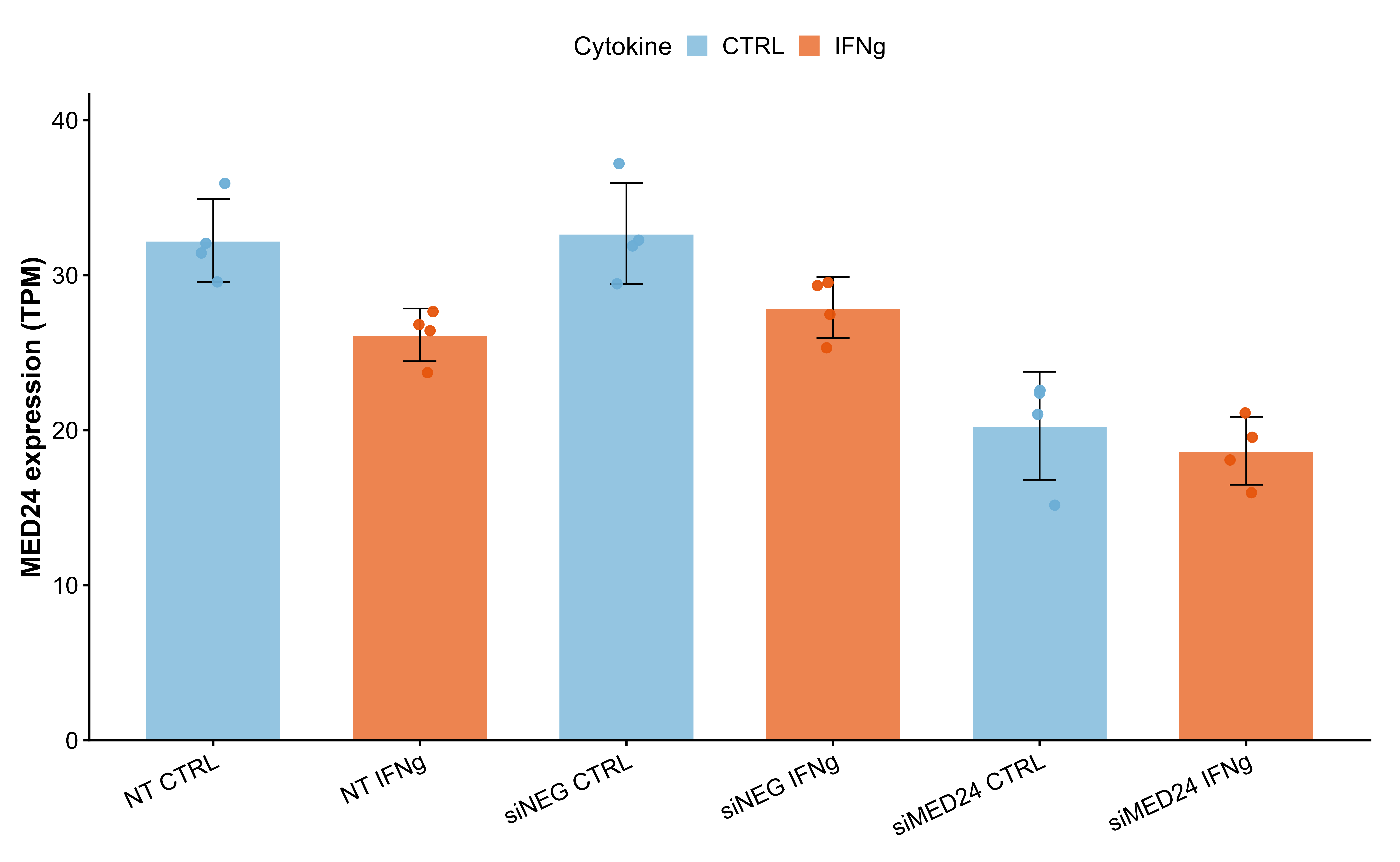

Figure S2. MED24 expression across the six groups. Gene-level TPM is shown for non-transfected (NT), siNEG and siMED24 cells under CTRL and IFNγ conditions. Bars represent the mean ± standard deviation, and points represent individual libraries (n = 4 per group).

The IFNγ-versus-CTRL heatmaps display 50 genes per transfection group selected by adjusted p-value . The updated siMED24-versus-siNEG heatmaps display all 14 genes with adjusted p < 0.05 under CTRL and the one gene with adjusted p < 0.05 under IFNγ (Figure S3).

For each heatmap, variance-stabilized expression values were converted to Z-scores within each gene across the libraries in that comparison. Knockdown heatmaps show the reference group first and the siMED24 group second, with samples ordered by pair. Red and blue indicate higher and lower relative expression, respectively.

For the IFNγ-versus-CTRL comparisons, significant-gene lists were matched by gene identifier and overlap was assessed separately for higher and lower expression using the two reporting criteria in Section S5. The overlap analysis shows 1,461 genes meeting both criteria in the same direction in all three groups among higher-expression genes, and 988 among lower-expression genes (Figure S4).

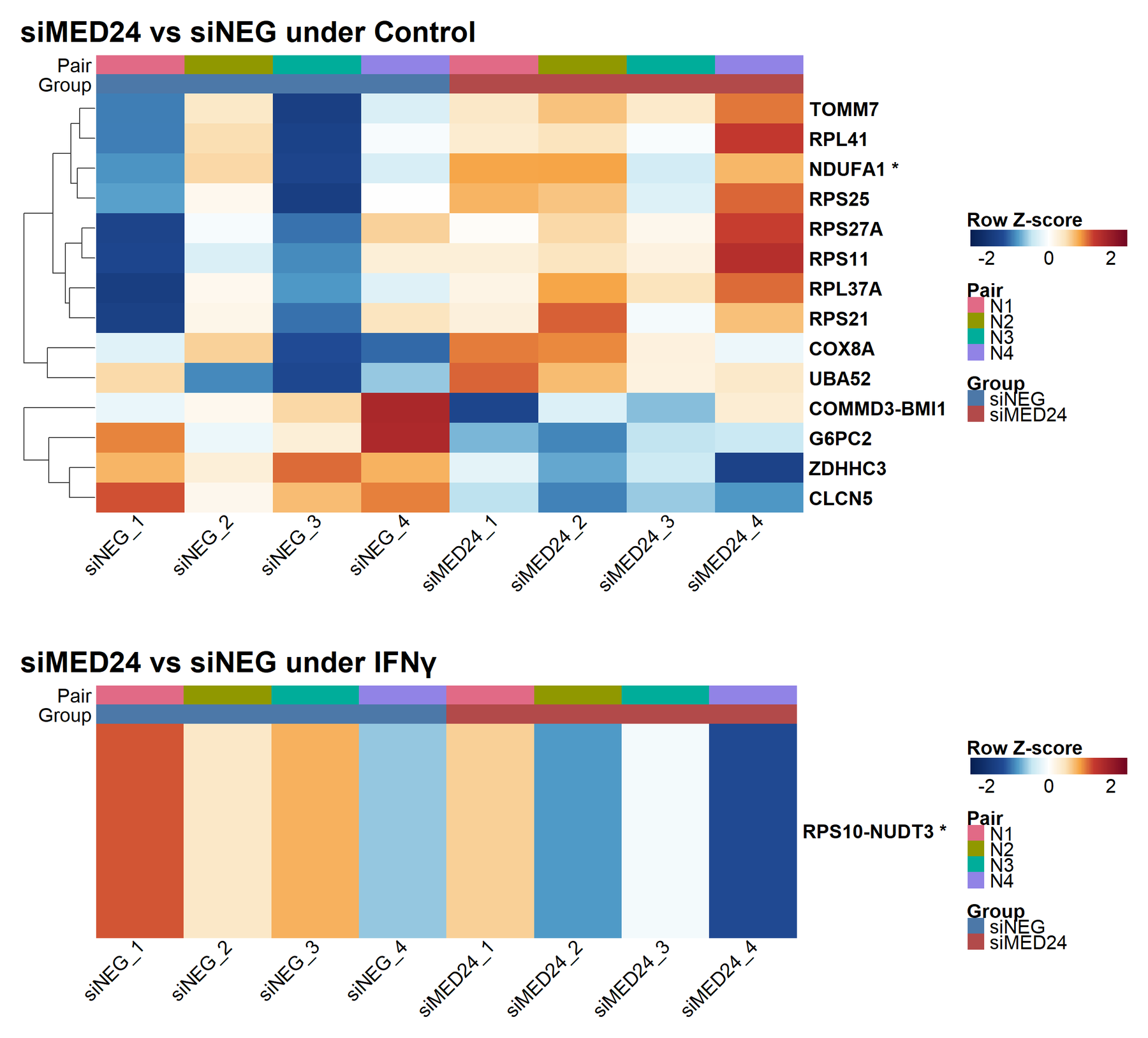

Figure S3. knockdown heatmaps. (A) siMED24 versus siNEG under CTRL, showing 14 genes with adjusted p < 0.05; NDUFA1 also meets the fold-change reporting threshold. (B) siMED24 versus siNEG under IFNγ, showing RPS10-NUDT3, the one gene with adjusted p < 0.05 and the fold-change threshold. Tiles are row Z-scores. Samples are arranged by pair.

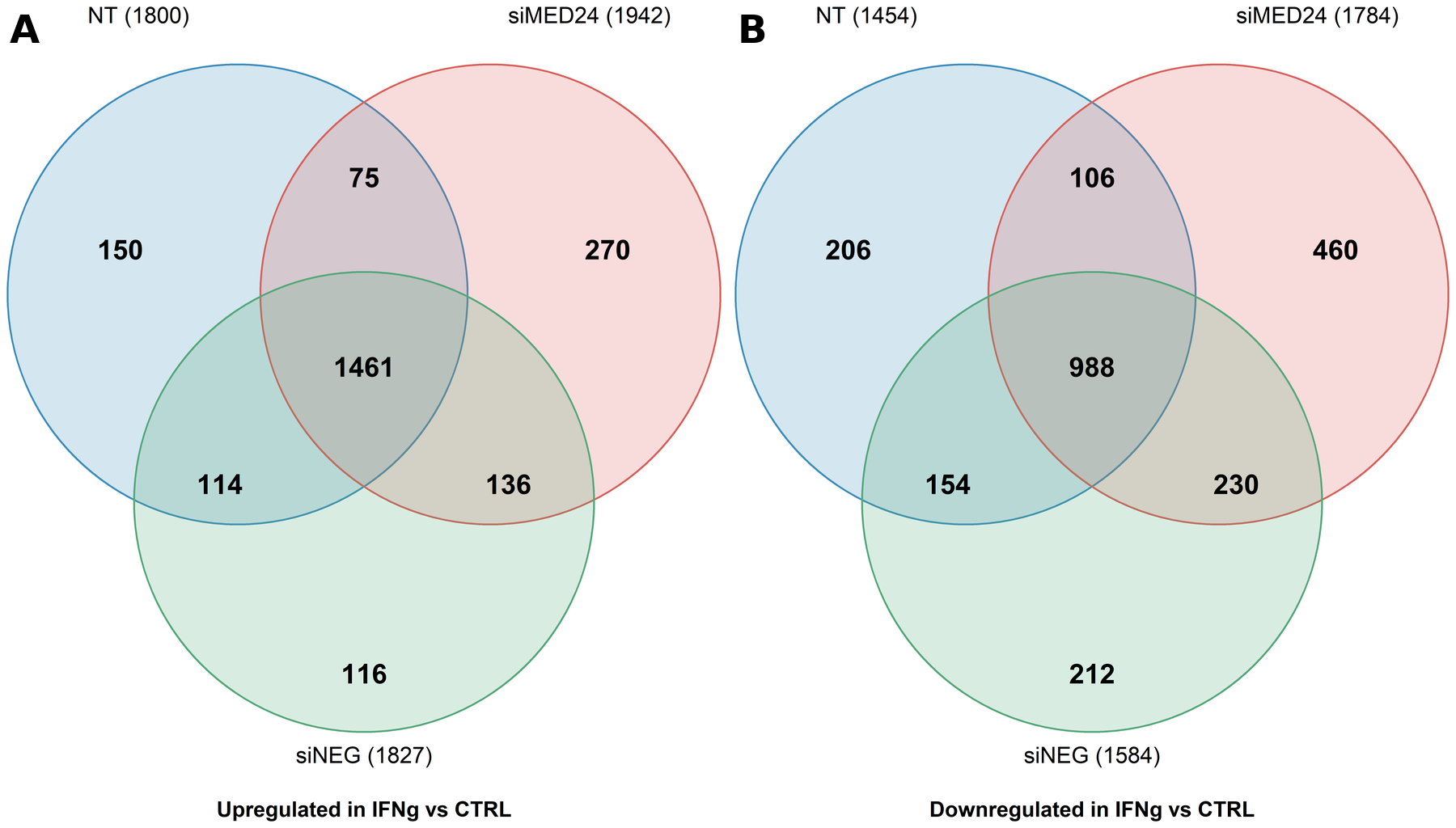

Figure S4. Overlap of IFNγ-responsive genes across transfection groups . (A) Genes with higher expression and (B) genes with lower expression in IFNγ versus CTRL in non-transfected (NT), siNEG and siMED24 cells. Numbers show gene counts in each region. The central overlap contains 1,461 higher-expression genes and 988 lower-expression genes that meet both reporting criteria in the same direction in all three groups.

The knockdown Venn plots show one higher-expression gene meeting both reporting criteria under CTRL (NDUFA1) and one lower-expression gene under IFNγ (RPS10-NUDT3), with no shared gene (Figure S5). The interaction heatmap and volcano plot show all six genes with adjusted p < 0.05; RPL36A and HBG2 also meet the fold-change reporting threshold (Figure S6).

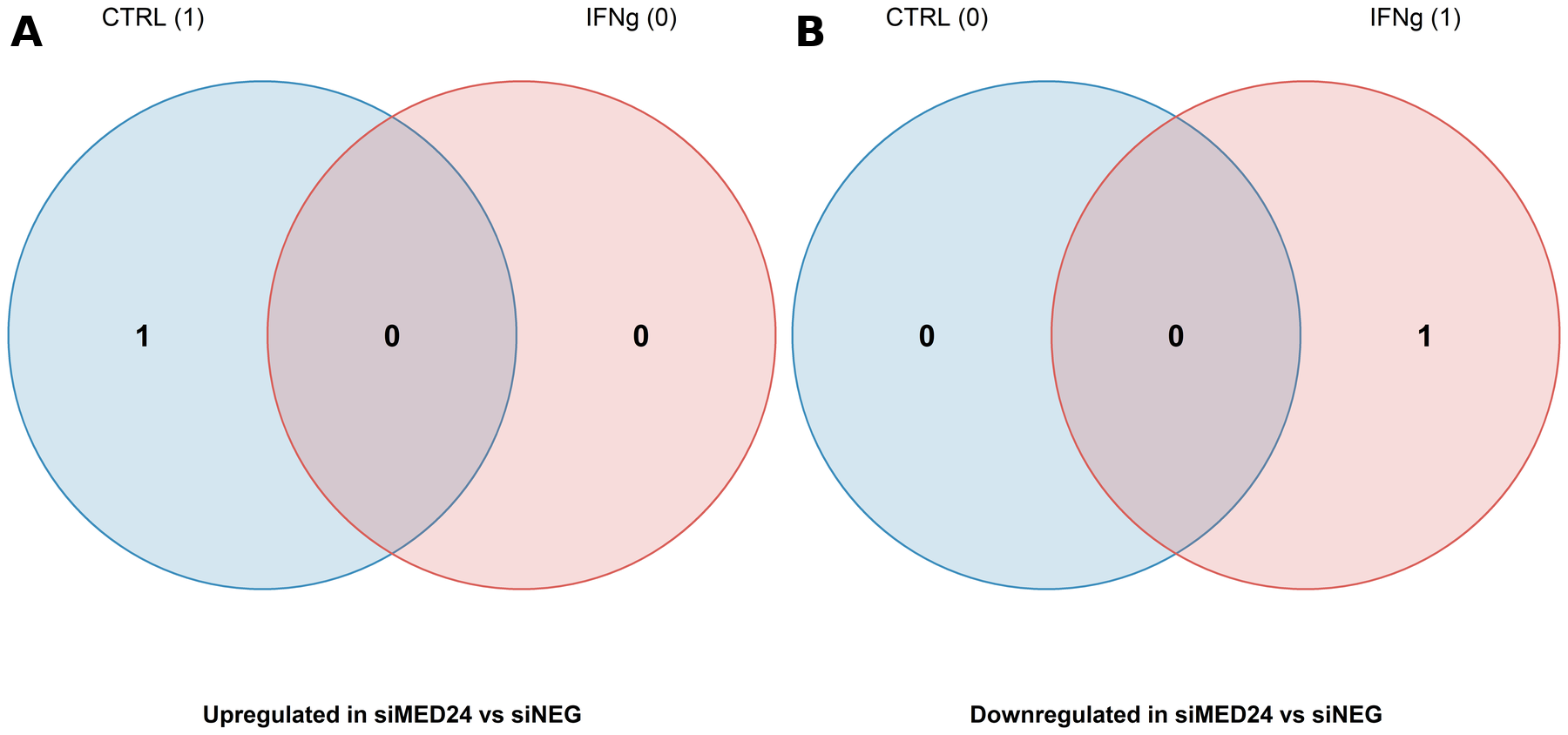

Figure S5. overlap of siMED24-versus-siNEG genes meeting both reporting criteria. (A) Higher expression in siMED24: one gene under CTRL (NDUFA1) and none under IFNγ. (B) Lower expression in siMED24: none under CTRL and one under IFNγ (RPS10-NUDT3). There are no genes in the overlap.

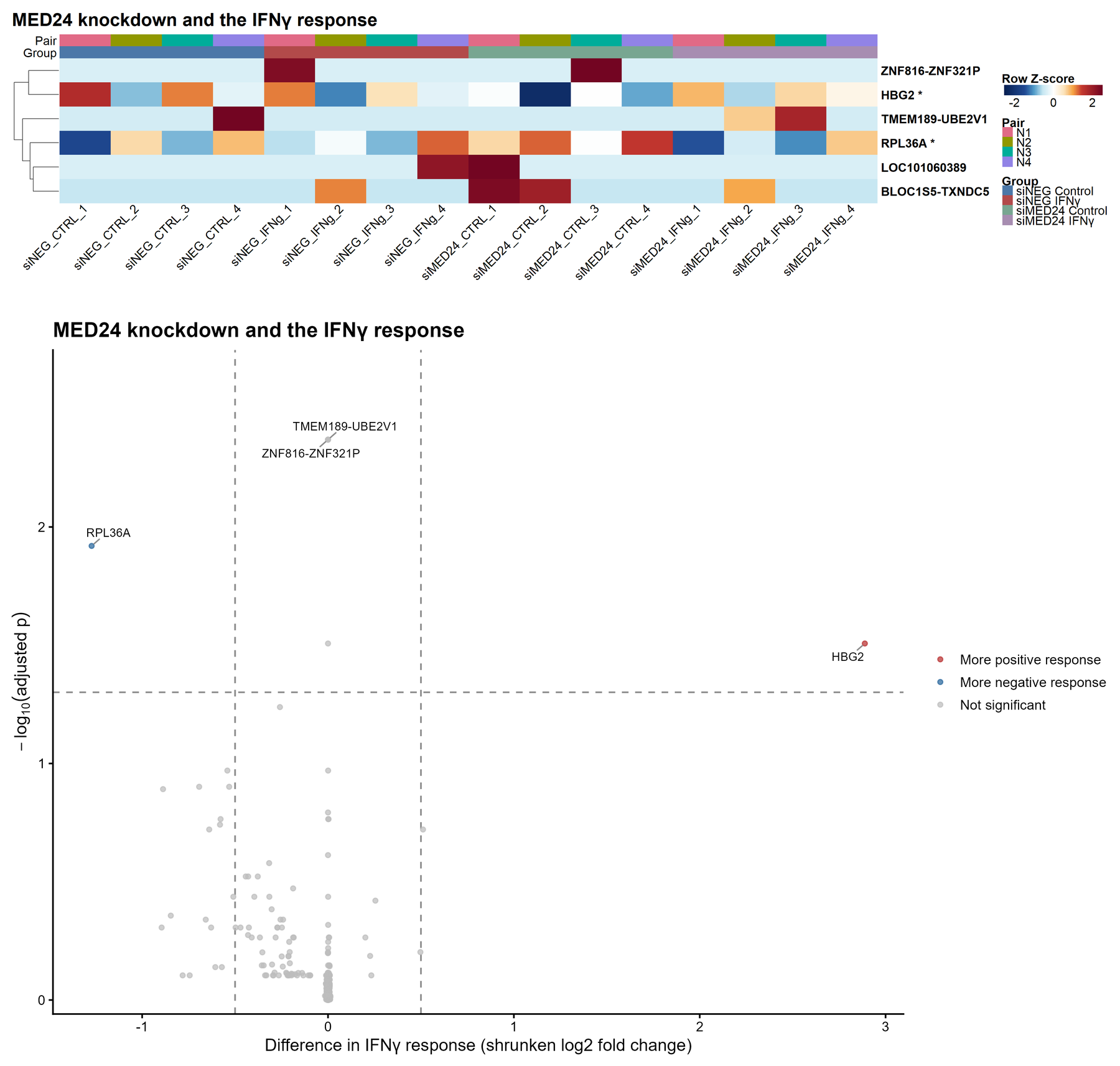

Figure S6. MED24 × IFNγ interaction results. (A) Heatmap of the six genes with adjusted p < 0.05, with row Z-scores across the 16 transfected libraries. (B) Interaction volcano plot; RPL36A and HBG2 meet both adjusted-p and fold-change reporting criteria. The interaction estimates the difference in IFNγ response between siMED24 and siNEG.

### S8 Software and data availability

Software, package and reference versions are listed in Supplementary Table S2.

Supplementary Table S2. Software and reference versions used for RNA sequencing analysis.

| Component | Version |
| --- | --- |
| nf-core/rnaseq | 3.19.0 |
| Nextflow | 25.04.4 |
| Singularity | 3.8.0 |
| OpenJDK | 18.0.1 |
| Salmon index construction | 1.10.2 |
| R | 4.3.2 |
| Bioconductor | 3.18 |
| tximport | 1.30.0 |
| DESeq2 | 1.42.1 |
| apeglm | 1.24.0 |
| clusterProfiler | 4.10.1 |
| org.Hs.eg.db | 3.18.0 |
| fgsea | 1.28.0 |
| msigdbr | 25.1.1 |
| ggplot2 | 4.0.1 |
| ComplexHeatmap | 2.18.0 |
| circlize | 0.4.17 |
