## Supplementary Figure S2 for "MED24, a subunit of the mediator complex, exerts proapoptotic, proinflammatory, and insulin-secretory functional effects in human and rodent beta-cell models"

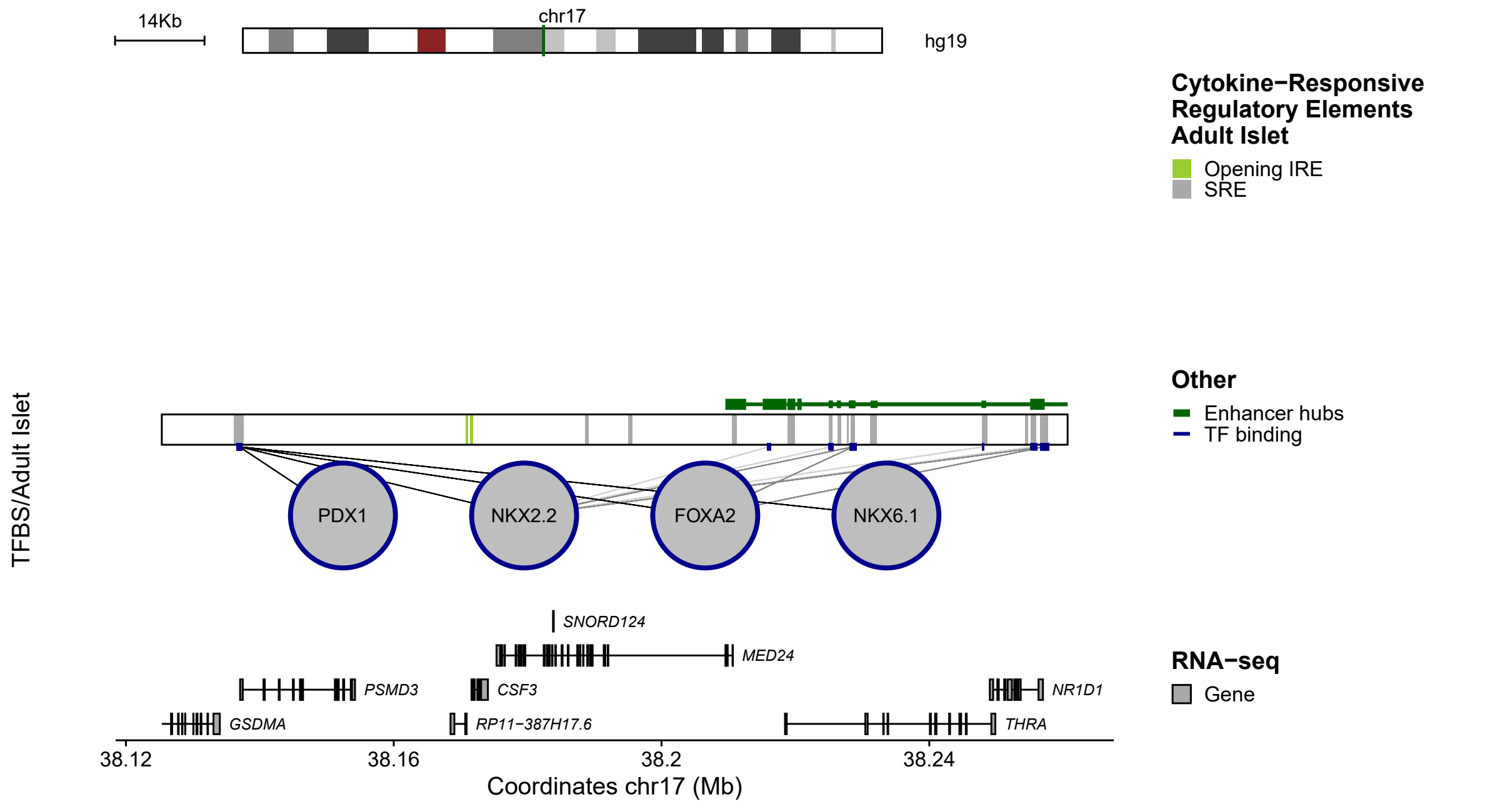

Supplementary Figure S2. **The genomic architecture around the MED24 gene.** The figure shows the regulatory landscape of the MED24 gene in human islets based on the Islet Regulome Browser (1), integrating islet chromatin maps (2), enhancer cluster annotation (3), and transcription factor binding data (4). Stable regulatory elements (SREs) (grey), open cytokine-induced regulatory elements (IREs) (light green), islet enhancer hubs (dark green), and beta-cell relevant transcription factor (TF) binding sites (dark blue).
